# Single-Cell and Multi-Omics Analyses Reveals Cellular Basis of Monoterpene Indole Alkaloid Accumulation in *Mitragyna speciosa*

**DOI:** 10.64898/2026.12.07.771923

**Authors:** Katherine Ransden, Larissa Laforest, Wendell Pereira, Pavithra Ramachandria, Collin J. Greenhalgh, Christopher Dervinis, Siva Rama Raju Kanumuri, Kelly Balmant, Abhisheak Sharma, Boone M. Prentice, Christopher R McCurdy, Satya Swathi Nadakuduti

**Author notes:** Correspondence: Satya Swathi Nadakuduti (SSN). Authors contributed equally (Katherine Ransden, Larissa Laforest).

## Abstract

*Mitragyna speciosa* (kratom), a *Rubiaceae* tree species, produces over 50 monoterpene indole alkaloids (MIAs) with pharmaceutical potential, including mitragynine, currently undergoing Phase I clinical evaluation for opioid use disorder. We constructed a high-quality, near telomere-to-telomere *de novo* genome assembly for *M. speciosa,* revealing a complex landscape of putative MIA biosynthetic hotspots across the genome and the evolutionary origins of an extended MIA biosynthetic gene cluster. We integrated targeted MIA profiling across six tissues with bulk RNA-seq and performed gene-MIA correlation analysis to associate gene expression patterns with metabolite accumulation profiles. Furthermore, we generated single-nuclei RNA-sequencing data from young leaves of *M. speciosa* to define the cellular organization of MIA biosynthesis. Cell-type-resolved expression profiles revealed spatial compartmentalization of MIA biosynthesis with seco-iridoid genes enriched in internal phloem-associated parenchyma cells, early MIA genes in the epidermis, and late MIA genes broadly expressed across both mesophyll and epidermal cells, contrasting with the idioblast-localized late-stage MIA biosynthesis observed in *Catharanthus roseus*. Matrix-assisted laser desorption/ionization (MALDI) imaging mass spectrometry resolved the spatial and temporal distribution of targeted MIAs in leaves and stems. Using high-dimensional weighted gene co-expression network analysis, we identified three transcriptional programs broadly associated with MIA biosynthesis. We also constructed an expanded gene regulatory network that uncovered candidate transcriptional regulators and previously uncharacterized genes linked to MIA metabolism. Metabolic fingerprinting revealed methoxylated upstream MIA precursors providing new insight into the biosynthetic origin of methoxylated MIAs. As a community resource, these multi-omic datasets have been integrated into a web application providing a unified framework for investigating the genetic and biochemical basis of MIA biosynthesis.

## INTRODUCTION

*Mitragyna speciosa* (kratom), is an ethnobotanical tree in the *Rubiaceae* family native to Southeast Asia, where it has traditionally been used as a stimulant, to combat fatigue, as analgesic, and alleviating opioid withdrawal (Brown et al. 2017; Han et al. 2020). These pharmacological effects are primarily attributed to monoterpene indole alkaloids (MIAs) and oxindole alkaloids which accumulate primarily in kratom leaves and stipules (Laforest et al. 2023) (Fig. 1A). Over 50 MIAs have been identified in kratom, many of which exhibit distinct biological activities that are strongly influenced by stereochemistry at the C-3 and C-20 positions (Flores-Bocanegra et al. 2020; Obeng et al. 2020). Notable kratom MIAs include mitragynine, a major bioactive constituent in the leaves and a partial human *µ*-opioid receptor (hMOR) agonist (Smith et al. 2023), its C-3 epimer, speciociliatine, and their hypothesized precursor corynantheidine, both of which exhibit higher binding affinity for the hMOR than mitragynine (Obeng et al 2023, Kambel et al 2022, Berthold et al 2021). In addition to activity at hMOR, these MIAs are known to interact with serotonin and adrenergic receptors and, in some cases, have higher affinities at these targets than the opioid receptors. For example, corynantheidine binds with highest affinity to alpha-1 adrenergic receptors and speciogynine, the C-20 epimer of mitragynine binds with highest affinity to serotonin (5HT1a) receptors while lacking hMOR agonist activity (Obeng et al. 2020; León et al. 2021). As a result of the polypharmacological nature of kratom alkaloids, they possess significant therapeutic potential, yet their biosynthetic mechanisms underlying the structural and stereochemical diversity of these compounds remain poorly understood. The complexity of the pathway, coupled with the incomplete characterization of key enzymatic steps, has hindered both fundamental investigations into alkaloid metabolism and scalable production of MIAs for biological and therapeutic studies. Recently, mitragynine received U.S. Food and Drug Administration clearance under an Investigational New Drug (IND) application, advancing to Phase I human clinical trials for the treatment of opioid use disorder (OUD) (ClinicalTrials.gov ID: NCT07204171). It is imperative that comprehensive resources be available to study MIA biosynthesis in *M. speciosa* to support biochemical and synthetic biology efforts to achieve pharmaceutical advances.

The current understanding of MIA biosynthesis in MIA-producing species involves the convergence of two primary metabolic branches that generate the monoterpene and indole moieties required for MIA formation. The plastid-localized methylerythritol phosphate (MEP) pathway supplies isoprenoid precursors that feed into the seco-iridoid branch of the pathway. Seco-iridoid biosynthesis begins with geranyl pyrophosphate, which is converted to geraniol and subsequently transformed through a series of oxidation, cyclization, glycosylation, and hydroxylation reactions to produce loganic acid (Fig. 1B). Loganic acid *O*-methyltransferase (*LAMT*) catalyzes the methylation of loganic acid to generate loganin, which is subsequently converted into secologanin by secologanin synthase (SLS). In parallel, the shikimate-derived anthranilate pathway produces the aromatic amino acid tryptophan, which serves as the precursor for the indole branch of MIA biosynthesis. Tryptophan is subsequently decarboxylated by tryptophan decarboxylase (TDC) to form tryptamine. The condensation of tryptamine and secologanin, catalyzed by strictosidine synthase (STR), yields strictosidine, the central intermediate and universal precursor of nearly all MIAs (Fig. 1C). The biosynthesis of MIAs is highly conserved up to the formation of strictosidine, across diverse MIA-producing species, including *Catharanthus roseus*, which produces the anticancer MIAs vincristine and vinblastine, *Ophiorrhiza pumila,* which produces camptothecin, a precursor for multiple anti-cancer therapeutics, and *Cinchona pubescens*, which produces the antimalarial MIA quinine (Li, Colinas, et al. 2025; Yang et al. 2021; Canales et al. 2022). Subsequent lineage- or species-specific downstream transformations of strictosidine generate remarkable structural diversity observed among MIAs. Strictosidine deglycosylation by strictosidine *β*-glucosidase (SGD) forms an unstable aglycone which rapidly rearranges into an iminium and is reduced by lineage-specific medium-chain alcohol dehydrogenase/ reductases (MDRs), giving rise to the branch point intermediates that underpin MIA scaffold diversification. Recent advances have challenged the traditionally linear biosynthetic route expected for all MIAs, with lineage-specific diversification of MIAs occurring both upstream and downstream of conserved biosynthetic steps. We recently reviewed these breakthroughs and their implications on the broader logic underlying MIA biosynthesis (Laforest and Nadakuduti 2026).

*M. speciosa* primarily accumulates corynanthe-type MIAs, which are derived from the reduction of the strictosidine aglycone to dihydrocorynantheine by the MDRs dihydrocorynantheine synthases (*DCS1/2*). *DCS1* produces both 20*S-* and 20*R*-dihydrocorynantheine epimers and has been shown to preferentially generate the 20*S* epimer *in planta*, whereas *DCS2* exclusively produces 20*R*-dihydrocorynantheine. Subsequent enol *O*-methylation of these intermediates yields the corresponding 20*S-* and 20*R*-corynantheidines (Fig. 1D). The downstream 9-hydroxylation/oxidation and enol *O*-methylation reactions hypothesized to convert 20*S-* and 20*R*-corynantheidine into mitragynine and its epimers speciogynine, speciociliatine, and mitraciliatine, remain unresolved.

Currently, no integrated genomic, transcriptomic, and metabolomic data from a single validated accession is available. This limitation is compounded by extensive variation in alkaloid profiles, leaf morphology, vein coloration among genetically verified *M. speciosa* accessions (Laforest et al. 2023; Ransden et al. 2026), leading to frequent misidentification and substitution of species in both commercial and research settings (Brown et al. 2017), and the potential for interspecific hybridization within the genus *Mitragyna* (Laforest et al., 2023). Consequently, comparisons among genomic, metabolomic, and pharmacological studies are often confounded by uncertainty regarding source material identity.

Traditionally, investigations into specialized metabolic pathways have been conducted at a whole tissue level. More recently, single-cell transcriptomics has emerged as a powerful approach for dissecting complex metabolic pathways at cellular resolution, enabling the identification of pharmaceutically relevant enzymes and pathway regulators (Li et al. 2023; Bui et al. 2025; Li, Wood, et al. 2025). Currently, however, only a limited number of medicinal plant species have been profiled at single-cell resolution. These studies have revealed substantial variation in the spatial organization of specialized metabolism. In species such as *Taxus brevofolia, Camellia sinesis,* and *Catharanthus roseus* (Kang et al. 2022; Wang et al. 2022; Zhan et al. 2023; Li, Wood, et al. 2025; Li et al. 2023; Bui et al. 2025), biosynthetic gene expression and metabolite accumulation is spatially compartmentalized and concentrated within specific cell types in needles or leaves. For example, MIA biosynthesis in *C. roseus* leaves is partitioned across three discrete cell types, with early pathway steps occurring in internal phloem-associated parenchyma (IPAP) cells, intermediate steps in the epidermis, and late pathway completed in idioblast cells where alkaloids accumulate (Li, Colinas, et al. 2025). In contrast, recent studies of other MIA-producing species such as *Cinchona pubescens* have reported broader expression patterns and less pronounced cellular specialization for portions of the pathway (Lombe et al. 2026). Still, direct comparisons and defining the cellular organization of MIA biosynthesis remain challenging because most studies have examined only specific tissues and incomplete portions of the pathway. For example, in *Camptotheca acuminata,* upstream seco-iridoid biosynthesis has been localized to specific cell populations, yet the cellular organization of downstream MIA biosynthesis remains unresolved (Wang et al. 2024; Bui et al. 2025). Together, these observations suggest that patterns of metabolic compartmentalization may be strongly influenced by tissue context and pathway coverage, underscoring the need for comprehensive analyses to define the spatial organization of MIA metabolism in *Mitragyna* and other MIA-producing species.

In this study, we employed single-nuclei RNA sequencing (snRNA-seq) of young *M. speciosa* leaves, which have been shown to have complex and highly active MIA metabolism, to investigate the cellular organization of MIA biosynthesis in this medicinally important species. We performed high-dimensional weighted gene co-expression network analysis (hdWGCNA) to further characterize cell-specific transcriptomic programs, and we built gene-regulatory networks to identify key transcription factors (TFs) and regulatory modules underlying MIA biosynthesis. To support these analyses, we generated a high-quality chromosome level genome assembly for a genetically verified, true-to-type *M. speciosa* using Oxford nanopore long-read and Hi-C chromosome conformation capture sequencing. We further generated a comprehensive bulk RNA-seq atlas encompassing stem, root, stipule, inflorescence, young leaf, and mature leaf to enable co-expression analyses, facilitate gene discovery, and complement leaf snRNA-seq by providing tissue-level transcriptional context. Targeted alkaloid profiling was integrated with these transcriptomic datasets to correlate MIA accumulation patterns with tissue- and cell-type-specific gene expression and prioritize candidate genes involved in MIA biosynthesis and regulation. In addition, we utilized matrix-assisted laser desorption/ionization mass spectrometry imaging (MALDI) imaging mass spectrometry (MS) to spatially validate MIA accumulation within leaf and stem tissues. Together, these complementary genomics, bulk and single cell transcriptomics, and metabolomic resources organized into a web application provide a comprehensive framework for dissecting kratom MIA biosynthesis at both tissue and cell-type resolution. The resulting resources establish a foundation for future studies of MIA biosynthesis, evolution, ecology, and pharmacology in *Mitragyna* and related species.

**Fig. 1.**
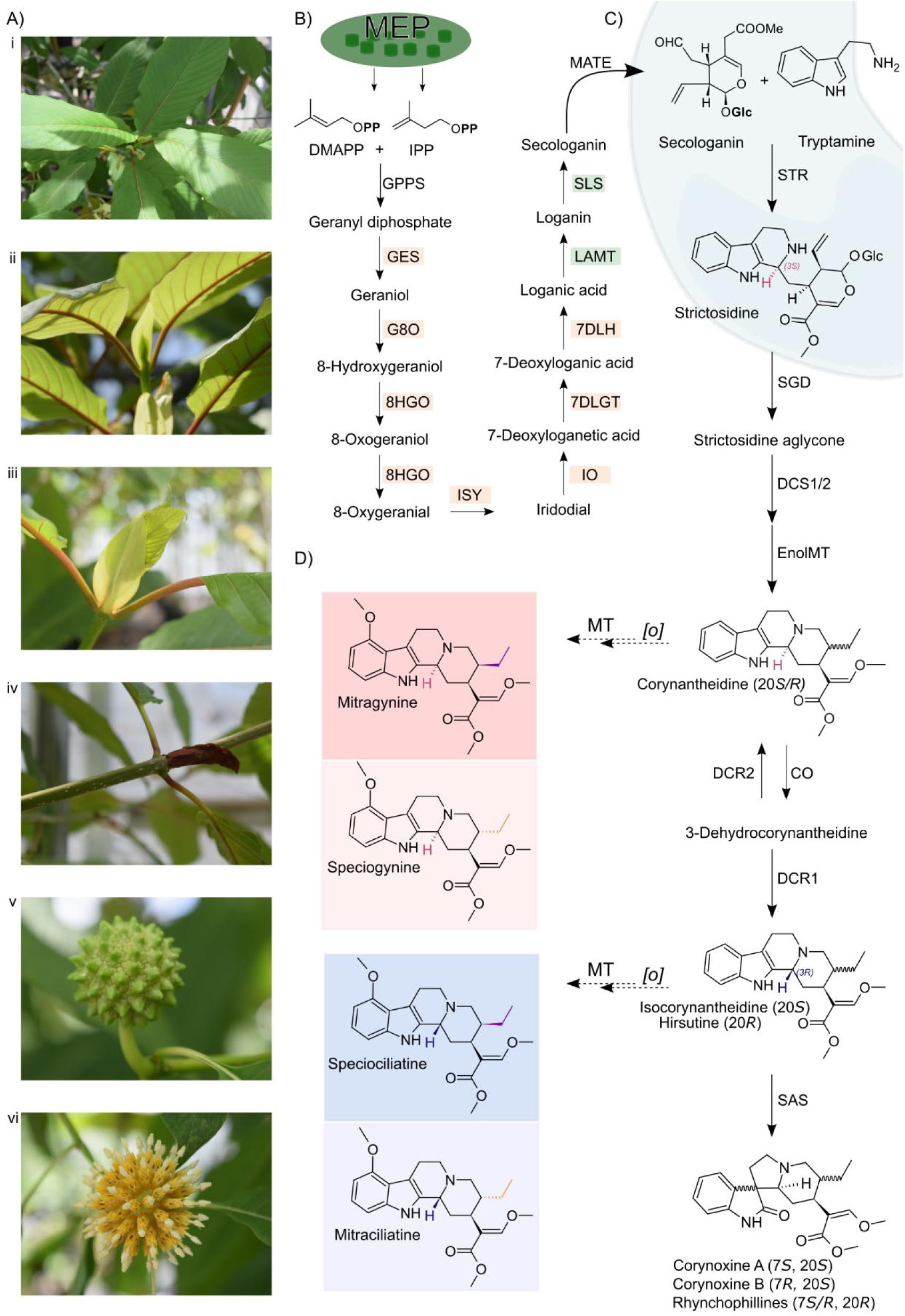
Morphological features of *Mitragyna speciosa* and an overview of monoterpene indole alkaloid (MIA) biosynthesis. A) (i) *M. speciosa* branch showing simple opposite leaves and whorled architecture. (ii) newly developing leaves are typically enclosed within protective interpetiolar stipules and, (iii) the leaves emerge from stipules as they expand. (iv) stipules typically senesce, dry and fall off as leaves mature, and internodes elongate. (v) globose multiflorous inflorescence at the bud stage and (vi) anthesis. B) The plastidial 2-C-methyl-D-erythritol 4-phosphate (MEP)-pathway supplies the isoprenoid precursors dimethylallyl pyrophosphate (DMAPP) and isopentenyl pyrophosphate (IPP) for (seco)iridoid biosynthetic pathway leading to secologanin biosynthesis. Secologanin is subsequently transported into the vacuole by a MATE transporter, where it undergoes condensation with tryptamine to form strictosidine, the central precursor of MIA biosynthesis. Enzymes are highlighted based on localization in internal phloem-associated parenchyma (IPAP) cells (tan) or epidermal cells (green) based on *in situ* hybridization in *C. roseus* (Miettinen et al. 2014). GPPS: Geranyl diphosphate synthase; GES: Geraniol synthase; G8O: Geraniol 8-oxidase; 8HGO: 8-Hydroxygeraniol oxidoreductase; ISY: Iridoid synthase; IO: Iridoid oxidase; 7-DLGT: 7-Deoxyloganetic acid glucosyltransferase; 7-DLH: 7-Deoxyloganic acid hydroxylase; LAMT: Loganic acid *O*-methyltransferase; SLS: Secologanin synthase; MATE1: Multidrug and Toxic Compound Extrusion protein/ secologanin transporter. C) MIA biosynthetic pathway overview. Solid arrows indicate known pathway steps, while dotted arrows show unknown or hypothesized reactions. STR: Strictosidine synthase; SGD: Strictosidine-*β*-glucosidase; DCS: Dihydrocoyrynantheine synthase; EnolMT: C17-enol *O*-methyltransferase; CO: Corynantheidine oxidase; DCR: Dehydrocorynantheidine reductase; SAS: Spirooxindole alkaloid synthase, also referenced to as 3eCIS (3-epicorynoxeine/isocorynoxeine synthase). D) Representative MIAs produced by *M. speciosa,* classified according to the stereochemistry at C3 and C20. Red and blue hydrogen atoms indicate the 3*S* and 3*R* configurations, respectively, while dark and light shading denotes the 20*S* and 20*R* configurations, respectively.

## RESULTS

### Chromosome-scale genome assembly of *M. speciosa*

We constructed a high-quality, near telomere-to-telomere, and nearly gapless *de novo* genome assembly for *M. speciosa* using long-read Oxford nanopore (109x), Illumina (10x), and Hi-C reads (132x, Supplementary Table S1). Survey using *K*-mer analysis (*K* = 21) estimated the *M. speciosa* nuclear genome at approximately 970 Mb (Supplementary Fig. S1) and manual estimation (total *K*-mer/cov) led to an 1.17Gb predicted genome size, slightly smaller than the flow cytometry estimate of 1.37 Gb (2C=1.4pg) (Laforest et al. 2023). Smudgeplot and spectral analysis show clear evidence of an allotetraploid genome structure (aaab = 0.96 %, aabb= 11.7%, Supplementary Fig. S1). Hi-C data facilitated ordering the assembled *M. speciosa* contigs, anchoring 96% of the assembly to 22 pseudochromosomes (Fig 2A), consistent with the reported chromosome count for *M. speciosa* (Brose et al. 2021) and representing double the chromosome number commonly observed in Rubiaceae species (Kiehn 1995; Kiehn and Berger 2023). Our final assembly, *M. speciosa* QQ244095, is highly contiguous and complete, totaling 623 Mb, with a scaffold N50 of 26.89 Mb and only 2 gaps (Fig. 2B, 2C, Supplementary Table S2). BUSCO (Benchmarking Universal Single-Copy Orthologues) analysis identified 98.8% of BUSCO genes as complete, including 88.5 % single-copy (S) and 10.3% duplicated (D) genes (Fig. 2B, Supplementary Table S3). *De novo* repeat annotation revealed that 49% of the *M. speciosa* genome is composed of repetitive sequences, with long terminal repeat (LTR) retrotransposons being the most abundant repeat element (19.19%, Supplementary Table S3). Evaluation of intergenic contiguity in our assembly revealed an LTR assembly index (LAI) of 15.82. Overall, assembly metrics indicated that our *M. speciosa* genome assembly is the most complete and contiguous genome assembly currently available for this species, with near-complete coverage of both genic and intergenic regions.

**Fig. 2.**
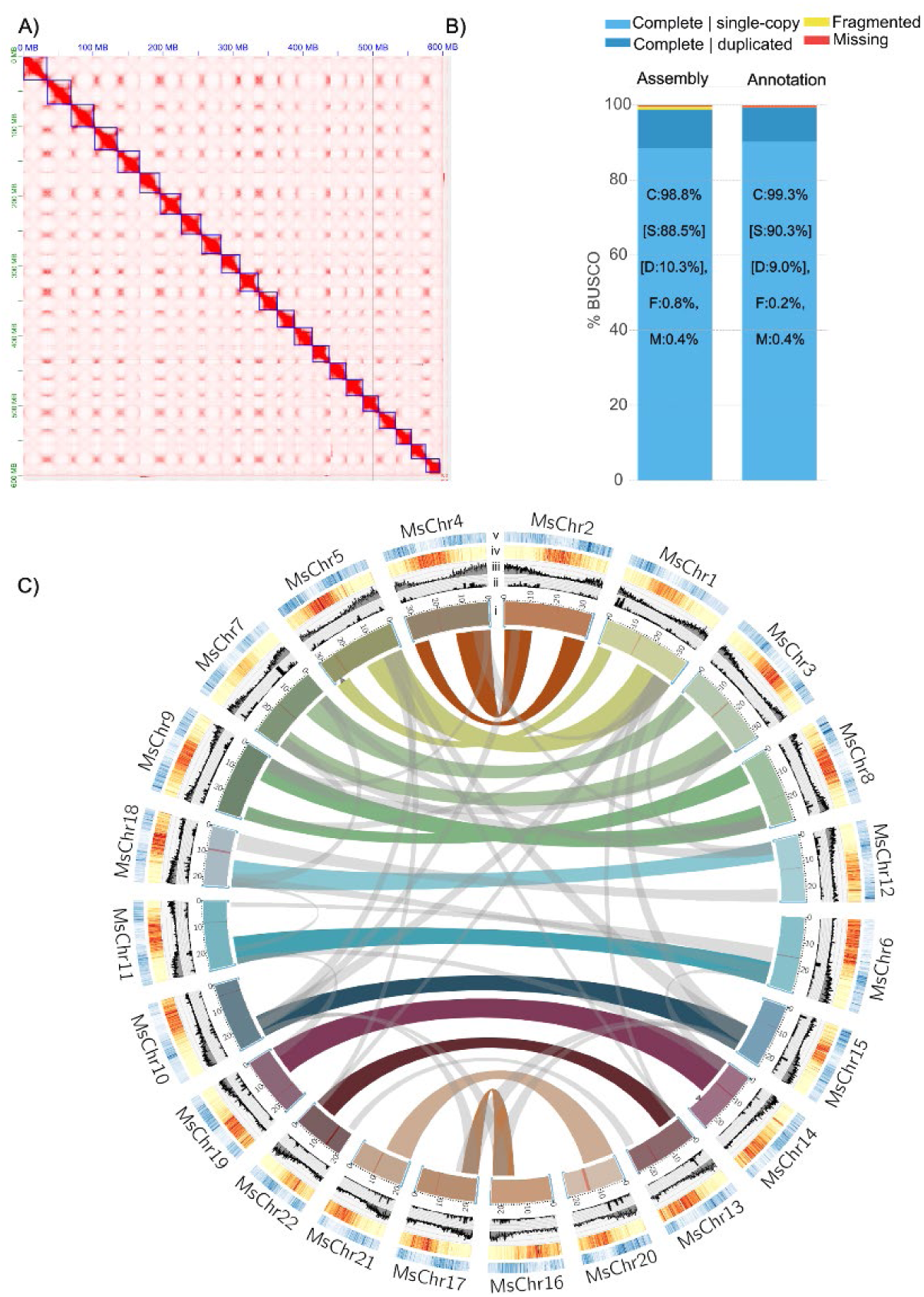
Chromosome-scale genome assembly and genomic features of *Mitragyna speciosa.* A) Hi-C contact map of the *M. speciosa* genome assembly comprising 22 pseudochromosomes. B) Assembly and annotation quality of the final scaffolded genome assembly based on the percentage of 1,614 embryophyta BUSCO (Benchmarked Universal Single Copy Orthologs). C) The Circos plot of *M. speciosa* genome depicts from innermost to outermost track: i) 22 pseudochromosomes, with red bands representing the predicted centromeric regions, and blue endcaps indicating identified telomeres. Assembly gaps are marked by black triangles. Links represent syntenic regions between chromosomes; ii) the number of genes within each tandem duplication array, defined as a cluster of genes separated by no more than 100 kb; iii) gene density per 50-kb window; iv) relative LTR proportion per 50-kb window; and v) relative non-LTR transposable element per 50-kb window.

### Gene prediction, functional annotation, and biosynthetic gene cluster identification

Gene models were predicted using BRAKER3, and structural predictions were further refined using Eviann. This integrated annotation approach resulted in 32,163 predicted genes in the *M. speciosa* genome, of which 32,016 were protein-coding. The completeness of the gene space was assessed using BUSCO software in the protein mode, revealing that 99.3% of the expected embryophyta lineage orthologs were present and complete in the *M. speciosa* annotation (90.3 % as single copy and 9.0% as duplicated; Fig. 2B; Supplementary Table S4). Additionally, Gene Ontology (GO) terms were assigned to 76% of the predicted genes, while 88% were functionally annotated using a combination of eggNOG-mapper and InterProScan (Supplementary Table S5; Supplementary Fig. S2).

*K*-mer spectral analysis (Supplementary Fig. S1) together with previous studies (Pootakham et al. 2022; Laforest et al. 2025), provide clear evidence that the *M. speciosa* genome has undergone a whole-genome duplication (WGD) event. Consistent with these findings, we identified extensive syntenic regions between the *M. speciosa* subgenomes, with approximately 51% (16,458) of the predicted genes residing within collinear blocks (Fig. 2C, Supplementary Fig. S1). Analysis of the predicted proteome revealed that only a small portion of genes (∼11 %) lacked identifiable paralogs (Supplementary Fig. S2), indicating extensive gene retention following the WGD event, although many conserved BUSCO genes have returned to single copy, likely through post-WGD fractionation. Interestingly, tandem duplication arrays were often retained within syntenic regions of homoeologous chromosomes but were not identical between subgenomes (Fig. 2). Differences in tandem array copy numbers between subgenomes suggest that subgenome-specific expansion of duplicated genes following WGD may have contributed to the functional divergence of homoeologous regions.

Putative seco-iridoid and MIA biosynthetic genes were annotated based on sequence similarity to functionally characterized seco-iridoid and MIA pathway genes from the model species *Catharanthus roseus*, as well as from the closely related *Cinchona pubescens* (top five BLASTp hits), and previously characterized genes from *M. speciosa* (Supplementary Tables S6 and S7). *TDC, STR*, and *MATE* are involved in a *STR* biosynthetic gene cluster (BGC) conserved in *Catharanthus roseus*, *Ophiorhizza pumila*, *Rauvolfia tetraphylla*, *Gelsemium sempervirens*, and many other MIA-producing species (Franke et al. 2019; Li et al. 2023; Cuello et al. 2024; Hwang et al. 2025; Laforest et al. 2025; Hao et al. 2026). We identified this cluster on *M. speciosa* Chromosome 21, forming the well-characterized *TDC-STR-MATE* BGC (Supplementary Fig. S3). Surprisingly, two *STR* BGCs were found on the homoeologous chromosome, Mschr20, one of them disrupted by a large genomic region. Upon further investigation, we found that this disrupting region contained two *CYP450* orthologs, one of them a homolog of tabersonine-16-hydroxylase (*T16H*, Supplementary Fig. S3), which catalyzes the first committed step in the vindoline biosynthetic pathway of *C. roseus*. Interestingly, another two *CYP450s* were identified in close proximity to the chromosome 21 *STR* BGC. In addition, homologs of 16-hydroxytabersonine-16-*O*-methyltransferase (*T16OMT1*), an enzyme involved in the biosynthesis of MIAs characteristic of Apocynaceae species, were found in a tandem array of 7 gene models annotated as *O*-methyl transferase immediately downstream of the STR BGC on chromosome 21 (Supplementary Fig. S3). The *M. speciosa T16OMT* homologs shared high sequence similarity with the recently reclassified *C. pubescens* serotonin-*O*-methyltransferase (Lombe et al. 2025). As such, we renamed those homologues OMT1_A1-5_.

Several additional genomic regions were enriched for MIA-biosynthetic genes, revealing a complex landscape of putative biosynthetic hotspots across the *M. speciosa* genome. On chromosome 1, tandem arrays of *STR* and *SGD* genes were identified, suggesting local expansion of early pathway genes. Chromosome 6 harbored a large cluster of *MDR*s, including the previously characterized *M. speciosa DCS*, located upstream of a tandem array of *isoflavone reductases* homologous to *M. speciosa 3-dehydrocorynantheidine reductase* (*DCR*). On chromosome 9, homologs of *geissoschizine oxidase* (*GO*, *CYP71D1V1*) and *tabersonine-3-oxygenase* (*T3O*, *CYP71D1V2*) formed a distinct BGC. Additional MIA-associated clusters included *MDR*s and *EnolMTs* on chromosome 11, a large cluster of *STR* and *MDR*s on chromosome 13, and a cluster of *MsSAS*/*Ms3eCIS* homologs on chromosome 16 (Supplementary Fig. 3).

We identified additional seco-iridoid biosynthetic genes in close proximity to the two homoeologous *TDC-STR-MATE* BGCs in *Mitragyna speciosa*. *Geraniol synthase* (*GES*) was located adjacent to both clusters, while orthologs of *7-deoxyloganetic acid hydroxylase* (*7DLH*) and *loganic acid methyltransferase* (*LAMT*) were identified downstream and upstream of the BGCs on chromosomes 21 and 20, respectively (Supplementary Fig. S3). The conserved association of these genes across both *M. speciosa* subgenomes prompted us to investigate whether a broader biosynthetic locus encompassing *TDC, STR, MATE*, *CYP450s*, *OMT*, *GES, 7DLH*, and *LAMT* is evolutionarily conserved across MIA-producing and non-MIA-producing species.

### Conservation and Genomic context of an extended MIA biosynthetic gene cluster

Because genes involved in MIA and seco-iridoid biosynthesis were enriched on chromosomes 20 and 21 of *M. speciosa*, we evaluated the extent of conservation of this clustering across eudicots. In addition to *M. speciosa*, we sampled MIA-accumulating species across several taxonomic ranks, including *Catharanthus roseus* (Apocynaceae), the camptothecin-producing *Nothapodytes nimmoniana* (Icacinales), and *Camptotheca acuminata* (Cornales, Nyssaceae; Supplementary Fig. S4). We also sampled several non-MIA-producing species representing intervening taxonomic lineages, including *Mussaenda lancipetala*, *Cordia subcordata*, and *Cnidium monnieri* representing lineages sister to the *Cinchonoideae subfamily*, the Gentianales order, and the lamiids clade, respectively (Supplementary Fig. 4). *Vitis vinifera* was included as an outgroup because it has undergone relatively few large-scale genomic rearrangements since the ancient triplication shared by core eudicots (Lorenzo and Cervantes 2026).

To investigate the evolutionary origin of the extended MIA locus, we first examined the conservation of genes acting upstream of MIA biosynthesis. The genomic regions containing *GES* and *7DLH* were broadly conserved across asterid lineages, indicating that these loci predate the emergence of specialized MIA metabolism. *GES* occurred within a conserved collinear region in most sampled eudicot lineages and was detected in all species examined except *N. nimmoniana* (Supplementary Fig. S4). Although no *C. acuminata GES* ortholog was detected in a synteny search using *M. speciosa* as the reference, a corresponding ortholog was recovered when synteny was evaluated relative to *V. vinifera*. Similarly, the seco-iridoid biosynthetic gene, *7DLH*, was collinear across the sampled asterids, except for *N. nimmoniana*, and no colinear *7DLH* ortholog was detected in *V. vinivera,* although an ortholog was present in the *V. vinifera* transcriptome (Supplementary Fig. S5). *MsLAMT* showed a more restricted pattern of syntenic conservation and was located within a conserved collinear block only among Gentianales species (Supplementary Fig. S5). BLAST analysis did not identify a homolog in *V. vinifera.* A characterized *LAMT* from *Nothapodytes tomentosa*, a camptothecin-producing relative of *N. nimmoniana*, shared 69% amino acid sequence identity with *MsLAMT* (Chen et al. 2025). A characterized *LAMT* has also recently been reported from *Cornus officinalis* (Cornales) (Zhang et al. 2025). Neither of these *LAMT* loci were collinear with the Gentianales LAMT-containing block. Thus, among the genes examined, the genomic contexts containing *GES* and *7DLH* were conserved across broader asterid lineages, whereas syntenic conservation of *LAMT* was restricted to Gentianales (Supplementary Fig. S5).

We next investigated the canonical *STR* BGC. In addition to *TDC, STR*, and *MATE*, the cluster contained two neighboring genes, a *CYP71* and an *OMT* in *M. speciosa.* The associated *CYP71* locus was conserved across Gentianales species examined, including the non-MIA-producing *M. lancepetala*, indicating that this genomic framework was established prior to divergence of subfamillies in Gentianales. We conducted BLAST searches against the non-redundant NCBI proteins database to identify the closest characterized homologs of the *CYP71.* Notably, the two *M. speciosa* homoeologous regions contained distinct sets of duplicated *CYP450*s related to characterized MIA-tailoring enzymes, suggesting ongoing lineage-specific diversification following polyploidization. For example, on chromosome 20, the syntenic region contained a *CYP450* gene-rich cluster that included homologs of *Tabernaemontana elegans* coronaridine 11-hydroxylase (*TeC11H*) (Mann et al. 2025) and *Tabernaemontana litoralis* coronaridine 10-hydroxylase (*TlI10H)*, enzymes catalyzing C10/C11 hydroxylation of iboga MIAs (Mai et al. 2024). In contrast, the chromosome 21 homeolog is most closely related to *Gelsemium sempervirens* rankinidine/humantenine-11-hydroxylase 3 (*RH11H3*), sharing 66% amino acid sequence identity (Franke et al., 2019). An additional set of duplicated *CYP450s* upstream of this region homologous to *TlI10H*, was present in only one *M. speciosa* subgenome. Although this duplicated region remained collinear with *C. roseus,* it was not conserved between the two *M. speciosa* subgenomes (Supplementary Fig. S6).

In contrast to the *CYP* genomic region, the *OMT* adjacent to the *STR* BGC lacked syntenic conservation outside *Mitragyna* species and was present in only one subgenome in both *Mitragyna* species, consistent with a recent local recruitment specific to only one genetic donor to the allotetraploid *Mitragyna* species (Supplementary Fig. S7). However, a downstream tandem *OMT* cluster was collinear and conserved across all Gentianales species examined and retained synteny with orthologous loci in *C. acuminata* and *V. vinifera*. Similar to the STR BGC associated *OMT*, the clustered *OMT*s were only present in one *Mitragyna* subgenome (Supplementary Fig. 7). One member of this *OMT* cluster was collinear with *VvASMT*, an *N*-acetylserotonin *O*-methyltransferase involved in plant melatonin biosynthesis, suggesting an ancestral association with tryptophan-derived metabolism. (Supplementary Fig. S7) (Byeon et al. 2015). To further explore this relationship, we examined additional genes involved in melatonin biosynthesis. Orthologs of tryptamine 5-hydroxylase (*T5H*), serotonin N-acetyltransferase (*SNAT*), and *ASMT* occurred within conserved collinear regions across most sampled eudicots (Supplementary Fig. S8). Furthermore, a *TDC1*-like pseudogene was identified in *V. vinifera*, downstream of the *MATE* and *GES* orthologs corresponding to the clustered *STR* BGC locus in MIA-producing species.

**Fig. 3.**
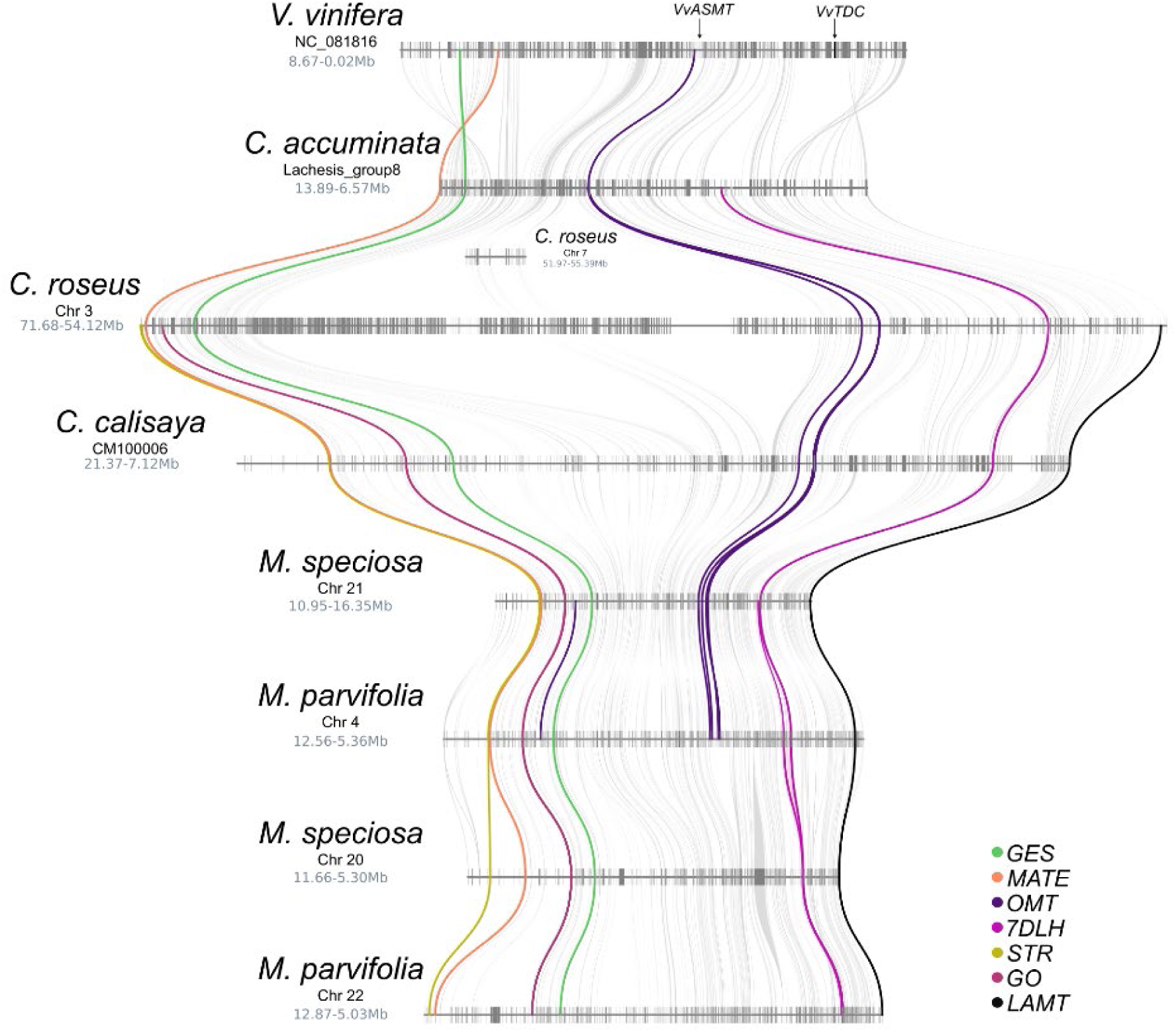
Expanded monoterpene indole alkaloid producing cluster in *M. speciosa* is conserved across MIA producing species and derived from ancestral indolamine BGC. Syntenic analysis reveals the conserved *STR* biosynthetic gene cluster (BGC) emerged from a partial melatonin BGC, and expanded in the Gentianales lineage, comprising *TDC, STR, MATE, CYP450s* (GO_A4_), *OMT, GES, 7DLH*, and *LAMT*. The BGC is conserved in both subgenomes of the *Mitragyna* species apart from a cluster of *OMT*, which are present in only one subgenome for each species. Translocation of an uncharacterized *OMT* homolog similar to the *OMT* tandem cluster is evident in the *Mitragyna* lineage, potentially an indicator of BGC expansion. In this case as well, only one *Mitragyna* subgenome contains an *OMT* directly within the *STR* BGC, rather than having the clusters dispersed.

Together, these analyses identified an extended genomic region in *M. speciosa* containing genes associated with both seco-iridoid and MIA biosynthesis, including *GES, 7DLH, LAMT, TDC, STR, MATE*, *CYP450s*, and *OMTs*. Components of this region showed distinct depths of syntenic conservation across the sampled eudicots, with *GES, 7DLH*, and the downstream *OMT* cluster showing broader conservation and *LAMT*, *STR*-associated *CYP450s*, and other locally recruited genes showing more lineage-restricted distributions (Fig. 3). We refer to this extended locus as the MIA BGC, encompassing the canonical *STR* BGC and adjacent seco-iridoid and MIA-associated genes. These analyses revealed a complex genomic architecture underlying MIA biosynthesis, including conserved ancestral loci, lineage-specific gene recruitments, and putative MIA pathway genes associated with the extended *TDC-STR-MATE* BGC. It remains unclear, however, whether conservation at a genomic level corresponded with conserved gene expression of MIA pathway genes at the tissue and cell-type level. To that end, we evaluated tissue-resolved and single-nuclei gene expression in *M. speciosa*.

### Integration of bulk RNA-seq and metabolite analyses reveals tissue and developmental regulatory axes of MIA biosynthesis in *M. speciosa*

We quantified targeted MIA accumulation in six tissues, including young (<4 cm) and mature leaves, stems, stipules, roots, and flower buds as well as generated a highly comprehensive bulk RNA-seq dataset from the corresponding tissues. Young leaves, followed by stipules accumulated the highest total MIA content among the tissues profiled (Supplementary Table S8, Fig. 4A). Young leaves had a profile dominated by corynantheidine and speciociliatine, while containing approximately half the mitragynine content observed in mature leaves. However, mature leaves accumulated the highest amount of mitragynine, and lacked detectable strictosidine, the central precursor for MIA biosynthesis (Fig. 4A, Supplementary Table S8). Stipules displayed an intermediate MIA profile, with high MIA content and nearly equal amounts of mitragynine and speciociliatine (Fig. 4A, Supplementary Table S8). They also accumulated the highest levels of paynantheine, indicative of enhanced production of 3*S*-methoxylated MIAs without a corresponding reduction of 3*R* MIA accumulation. Notably, the oxindole alkaloids corynoxine-A, corynoxine-B, and speciofoline accumulated predominantly in stems and young leaves, with relatively low amounts in other tissues. Overall, these results reveal a developmental shift in MIA composition, with young leaves and stipules enriched in 3*R*-MIAs, whereas mature leaves exhibit a predominantly 3*S*-MIA profile. Total alkaloid abundance varied substantially across tissues and developmental stages, consistent with our findings and previous studies demonstrating that MIA biosynthesis and accumulation in leaves is developmentally regulated (Laforest et al. 2023; Ransden et al. 2026). Although roots had the lowest overall MIA content among all tissues, they accumulated elevated levels of strictosidine. Notably, roots were the only tissues sampled in which mitragynine and speciogynine were not detected, although their corresponding 3*R* epimers, speciociliatine and mitraciliatine, respectively, were detected. Strictosidine and corynantheidine were the only 3*S* MIAs detected in roots, indicating a distinct alkaloid profile relative to aerial tissues. In *Cinchona pubescens,* a member of the Rubiaceae family, hydroxylation and subsequent methylation occur upstream of strictosidine formation, producing substituted strictosidines (Lombe et al. 2025; Lombe et al. 2026). This finding raises the possibility that a similar pathway may operate in the closely related *Mitragyna speciosa.* We performed qualitative metabolite profiling across multiple tissues, including young leaves, mature leaves, stipules, stems, and roots (Appendix I). Our analysis identified compounds matching the mass transition of hydroxylated strictosidine (*m/z* 547.2->530.2) in multiple tissues, with the highest quantity based on internal standards present in stipules (Supplementary Fig. S9 A). Compounds matching the mass transition of methoxylated strictosidine (*m/z* 561.39->399.25) were also detected in all tissue types except stems (Supplementary Fig. S9 B).

The distinct alkaloid profiles observed across tissues provided an opportunity to associate metabolite accumulation with gene expression. To identify expressed biosynthetic genes and examine transcriptional regulation of MIA metabolism, we utilized our transcriptome dataset from six tissue types as described above (Supplementary Fig. S10). A total of 20,246 genes were expressed across all tissues and developmental stages (at a minimum average log_2_CPM of 1 in all tissues). Stipules exhibited the least distinct expression profile, with only 119 uniquely expressed genes, whereas roots displayed the most distinct transcriptomic profile, with 1,016 uniquely expressed genes. Interestingly, genes uniquely expressed in stipules were enriched for monooxygenase and strictosidine synthase molecular functions, consistent with an enhanced MIA biosynthetic activity in this tissue (Supplementary Table S9). Gene Ontology enrichment analysis of the 500 genes most significantly upregulated in stipules relative to young leaves identified significant enrichment of UDP-glycosyltransferase activity (GO:0008194), oxidoreductase activity acting on CH-OH groups of donors (GO:0016616 and GO:0016614), and monooxygenase activity (GO:0004497) (Supplementary Table S10).

**Fig. 4.**
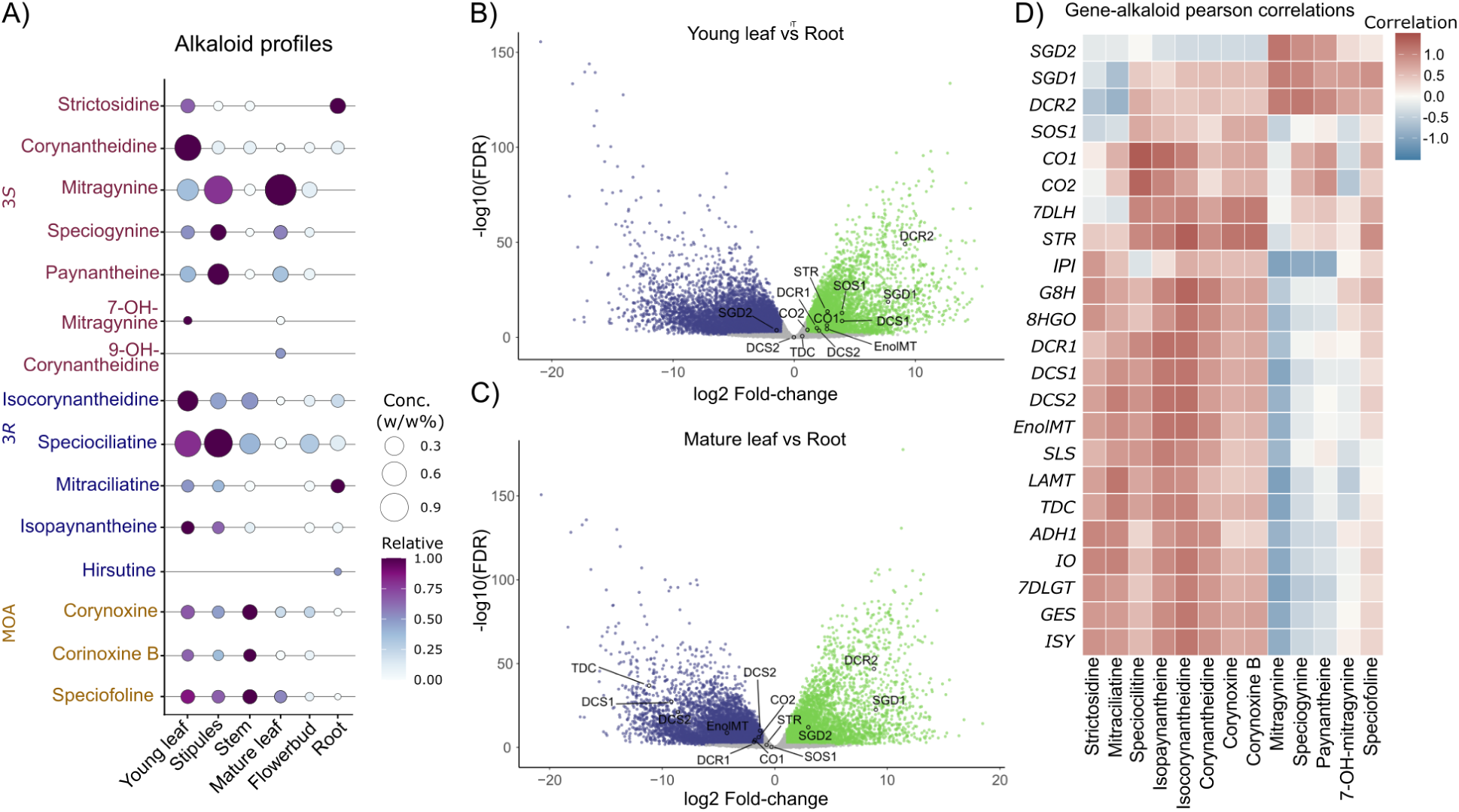
Integration of targeted monoterpene indole alkaloid (MIA) analyses and bulk RNA-seq across *M. speciosa* tissues. A) Relative and absolute (w/w% dry weight) accumulation of targeted monoterpene indole alkaloids (MIAs) across *M. speciosa* tissues, ordered from highest to lowest total MIA accumulation. Relative abundances are normalized to the minimum and maximum values observed for each MIA quantified across all tissues. Missing values indicate measurements below the lower limit of quantification (BLLOQ). Differential gene expression patterns between B) young leaf and root and C) mature leaf and root. D) Pearson correlation analysis between transcript abundance and MIA accumulation across all sampled tissues.

Some incongruities between transcript abundance and metabolite accumulation were noted. For example, *CO1* and *CO2*, genes encoding the enzymes catalyzing epimerization toward 3*R* MIAs, were expressed at significantly higher levels in stipules than in young leaves, despite 3*R* alkaloid isocorynantheidine accumulating to higher concentrations in young leaves (Supplementary Fig. S11; Supplementary Table S8). In addition, although *DCS1* (the characterized 20*S* producing homolog) expression in young leaves was significantly higher than in stipules, the content of 20*S* MIA (mitragynine and speciociliatine) was markedly higher in stipules compared to young leaves, suggesting the existence of additional enzymatic routes to 20*S* corynantheidine-type MIAs (Supplementary Fig. S11; Supplementary Table S8). Likewise, increased accumulation of the 9-methoxylated alkaloids mitragynine, speciociliatine, paynantheine, and speciogynine in stipules was accompanied by depletion of their putative precursor corynantheidine, despite lower expression of most characterized MIA biosynthetic genes in stipules relative to young leaves. In comparison to mature leaves and root tissue, MIA biosynthetic genes were upregulated in stipules (Supplementary Fig. S12).

We then compared leaf transcriptomes with those of roots, the tissue exhibiting the lowest overall MIA accumulation. As expected, most iridoid and MIA biosynthetic genes were significantly upregulated in young leaves, consistent with the elevated alkaloid content observed in this tissue (Fig. 4B, Supplementary Fig. S13). Notable exceptions included *TDC*, *OMT1*, and *MATE1*, which were not differentially expressed (Supplementary Fig. S13). However, these expression patterns did not support a simple aerial-versus-underground regulatory model. Relative to roots, mature leaves exhibited lower expression of nearly all iridoid biosynthetic genes (Fig. 4C, Supplementary Fig. S13), as well as most early- and late-pathway MIA biosynthetic genes, despite accumulating high levels of mitragynine and possessing higher total MIA content (Fig. 4).

Notably, several MIA biosynthetic genes remained highly expressed in mature leaves despite the widespread downregulation of the MIA biosynthetic pathway relative to roots, suggesting that expression of a subset of pathway components may be sufficient in sustaining alkaloid accumulation. Two *DCR* homologs, *DCR2* and *DCR_A4_*, were significantly upregulated in mature leaves compared to roots (Fig. 4). *DCR2* catalyzes the reduction of 3-dehydrocorynantheidine to 3*S*-corynantheidine (McDonald et al. 2025), whereas *DCR1* produces its C-3 epimer, isocorynantheidine. While *DCR2* was consistently highly expressed across leaf tissues, *DCR1* was expressed highly in young leaves likely contributing to the predominance of 3*R* MIAs (Supplementary Fig. S14). The differential regulation of these paralogs potentially contributes to tissue-specific partitioning of 3*S*- and 3*R*-MIA stereoisomers, illustrated by the low correlation of 3*S* methoxylated MIA with most putative pathway genes (Fig. 4D). Consistent with this hypothesis, flower buds, stems, and roots exhibited substantially higher expression of *DCR1* relative to *DCR2*, mirroring the predominance of 3*R* MIAs in these tissues (Supplementary Fig. S14; Supplementary Table S10).

To investigate the developmental regulation of MIA biosynthesis, we compared mature and young leaves. Expression of both iridoid and MIA biosynthetic genes declined substantially during leaf maturation, in parallel with the corresponding reduction in total MIA content measured by targeted metabolite analyses (Supplementary Fig. S15). Among the highest expressed homologs of the upstream biosynthetic genes *STR* (g028135), *TDC* (g025587/028134), and *MATE* (g001770) gene expression was consistently greatest in young leaves and lowest in mature leaves. *DCS1 (g016070)*, *DCS2 (g016073)*, and *EnolMT (g014334)* were also significantly downregulated in mature leaves, providing a potential transcriptional basis for the decreased accumulation of corynantheidine in this tissue (Supplementary Fig. S15; Supplementary Table S8). Likewise, expressions of *CO1*, *CO2*, and *DCR1*, which promote biosynthesis of 3*R* MIAs, were markedly reduced in mature leaves relative to young leaves, consistent with the developmental shift away from 3*R* alkaloid production. Together, these results demonstrate that leaf maturation is accompanied by transcriptional remodeling of the MIA pathway that influences both overall alkaloid abundance and stereochemical composition.

Stems accumulated unexpectedly high concentrations of MIAs, including the highest abundance of speciofoline, the only 9-hydroxylated MIA detected across all tissues. Relative to roots, *STR* and *SAS*, the only enzyme currently known to convert 3*R* MIAs into their oxindole derivatives, were significantly upregulated in stems relative to roots, whereas most other characterized MIA biosynthetic genes showed no significant expression differences (Supplementary Fig. S16).

### Single-nuclei RNA-sequencing reveals cell type-specific sequestration of upstream seco-iridoid biosynthesis and distributed post-strictosidine metabolism in *M. speciosa* leaves

Given the pronounced cell-type specialization of MIA biosynthesis reported in other Gentianales species, we next generated a single-nucleus transcriptomic atlas (snRNA-seq) of young (< 4 cm) leaves of *M. speciosa* leaves and characterized cell-type-specific expression patterns to resolve the cellular basis and reconstruct the spatial organization of MIA metabolism in *M. speciosa.* Young leaves were selected for snRNA-seq because they exhibited active MIA biosynthetic transcriptomic profile, accumulated the highest total MIA content, and contained the broadest diversity of MIAs among the tissues examined (Fig 4A). In addition, young leaves also accumulated the highest levels of strictosidine, the central precursor for MIAs, among aerial organs together with abundant downstream metabolites including corynantheidine and isocorynantheidine (Fig 4A), indicating that they are major sites of active MIA biosynthesis.

We investigated the cellular organization of MIA biosynthesis and obtained gene expression profiles of 27,570 genes across 10,379 cells, grouped into 8 clusters (Fig. 5A). Six cell types were identified using *A. thaliana* and *C. roseus* marker gene orthologs, including IPAP (internal phloem-associated parenchyma), vasculature, epidermis, proliferating epidermis, mesophyll, and proliferating cells (Supplementary Fig. S17, Supplementary Table S11). To examine cell type-specific expression of upstream MIA biosynthetic genes in *M. speciosa*, we analyzed the snRNA-seq dataset by conducting homology-based searches with functionally characterized genes from *C. roseus* as a reference (Supplementary Table S12). The candidate homologs representing MEP and seco-iridoid pathway genes, from the MEP gene 1-Deoxy-D-xylose-5-phosphate synthase (*DXS*) through to *SLS* were identified and examined across cell types (Fig. 5B, Supplementary Table S12). Most candidate genes associated with seco-iridoid biosynthesis (*DXS-7DLH*) exhibited highly specific expression in IPAP cells (cluster 7). This expression pattern mirrors the well-established localization of seco-iridoid biosynthesis in *C. roseus* and *C. acuminata* (Li et al. 2023; Wang et al. 2024) suggesting a conserved cellular organization of the upstream MIA pathway in *M. speciosa.* Notably, for most pathway genes with multiple candidate homologs, only a single homolog exhibited significant differential expression across cell types, suggesting that these genes represent the predominant functional copies associated with seco-iridoid biosynthesis in *M. speciosa* leaves (Fig. 5B).

A major distinction between the MIA-producing species *C. roseus* and *M. speciosa* lies in the degree of cellular compartmentalization of MIA biosynthesis. In *C. roseus*, distinct segments of the pathway are partitioned among IPAP cells, epidermal cells, and idioblasts/laticifers within the leaf (St-Pierre et al. 1999; Burlat et al. 2004; Li et al. 2023). Consistent with this organization, the upstream seco-iridoid pathway in *M. speciosa* also showed IPAP-specific expression. However, we did not detect expression of established idioblast cell marker genes in *M. speciosa,* suggesting the absence of a transcriptionally distinct idioblast-like population in our dataset (Fig 5A, Supplementary Fig S17, Supplementary Table S12). Instead, genes involved in downstream MIA biosynthesis were expressed broadly across epidermal and mesophyll clusters, indicating a less pronounced degree of cellular specialization for later steps of the MIA pathway compared with *C. roseus*.

**Fig. 5.**
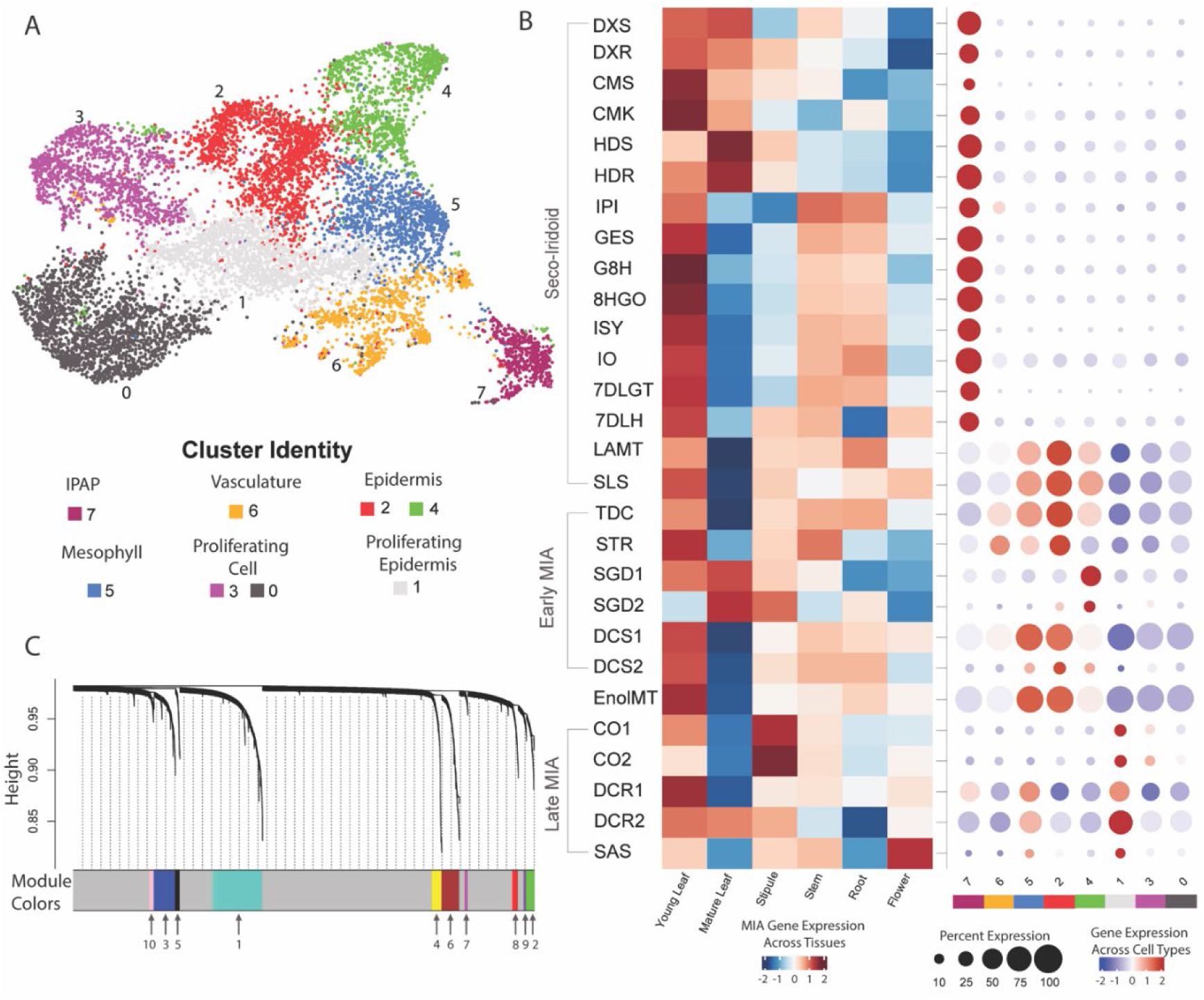
Single-nucleus transcriptomics reveals IPAP-enriched iridoid biosynthesis and distributed MIA metabolism across leaf cell clusters in *M. speciosa.* A) UMAP depicting the clustered nuclei and corresponding cell type identity. B) Gene expression heatmap from bulk RNA-seq data from different tissues and dotplot from snRNA-seq showing previously characterized genes in the MIA biosynthetic pathway arranged from the MEP pathway through late MIA biosynthesis. Details of genes used are provided in Supplementary Table S12. C) Dendrogram of hdWGCNA depicting module assignment.

For example, the genes *LAMT* and *SLS,* which catalyze the final steps of secologanin biosynthesis (Fig. 1), exhibited broad expression across multiple cell types, although transcript abundance was greatest in epidermal cluster 2 (Fig. 5B). Similarly, early MIA pathway genes, including *TDC* and *STR,* were predominantly expressed in epidermal cell clusters, consistent with observations in *C. roseus* (Li et al. 2023), but also showed appreciable expression in mesophyll cluster. Overall, downstream MIA biosynthetic genes exhibited generally low but widespread expression across cell types, with enrichment in epidermal and mesophyll clusters. These findings suggest that unlike *C. roseus,* where late pathway steps and alkaloid accumulation are tightly restricted to specialized idioblasts, MIA biosynthesis in *M. speciosa* is less spatially compartmentalized, with downstream biosynthetic steps distributed across multiple cell types.

Interestingly, genes involved in the formation of diverse 3*R*-MIAs through the epimerization of 20*S*-corynantheidine (3*S*) to 20*S*-isocorynantheidine (3*R*) are preferentially expressed in the cluster annotated as proliferating epidermal cells. These included the corynantheidine oxidases *CO1* (*CO_A4_; g*015825) and *CO2 (CO_A3_;* g015821), the dehydrocorynantheidine reductases *DCR1* (*DCR_A3_;* g016413) and *DCR2 (DCR_A5_;* g016417), and the *CYP450* enzyme *SAS (SAS_A5_;* g030223). Given that young leaves are a major site of 3*R* MIA accumulation, the preferential expression of these genes in proliferating epidermal cells suggests that this cell population serves as a principal site of 3*R*-MIA biosynthesis during early leaf development.

To further characterize cell-specific regulatory programs in *M. speciosa* leaves, we used high-dimensional weighted gene co-expression network analysis (hdWGCNA) on the snRNA-seq dataset (Supplementary Table S10). Whereas clustering analysis identified discrete cell populations and revealed the spatial partitioning of MIA pathway genes, hdWGCNA enabled the identification of co-expression modules associated with specific cell types and biosynthetic functions. This analysis identified ten modules (Fig. 5C, Supplementary Table S13), with module 5 containing all genes associated with the MEP and seco-iridoid pathways up to the production of loganic acid (Fig. 5B), excluding *GPPS*. In contrast, genes functioning downstream of *7DLH*, together with the early MIA biosynthetic genes and a subset of late MIA pathway genes, clustered within module 1, indicating a coordinated transcriptional program for alkaloid biosynthesis. Notably, *DCR1* and *DCR2* were assigned to different co-expression modules (Supplementary Table S13), suggesting that the biosynthesis of 3*S*/3*R* MIAs may be subject to distinct regulatory mechanisms. Consistent with this hypothesis, *CO* and *DCR2,* involved in 3*S* MIA formation, were co-expressed within module 8, and differentially expressed in cluster 1, while *DCR1* was assigned to module 6 and differentially expressed in clusters 1 and 5, supporting the divergence of a specialized regulatory network associated with 3*S* and 3*R*-MIA biosynthesis.

Close examination of co-expression modules revealed coordinated regulation of specialized metabolism with specific developmental or morphological processes. Module 1 was enriched for genes associated with plant growth and differentiation, such as genes involved in trichome development, biosynthesis of bicyclic nitrogen-containing primary metabolites.

Additionally, the module was also enriched for genes associated with cell wall biogenesis, remodeling, and modification, particularly those implicated in cell wall restructuring during stress responses were enriched in module 1. Module 5 was enriched for genes involved in ROS detoxification, generation of reducing equivalents, and glycolysis, respiration or ATP dependent plastid metabolism (Supplementary Fig. S18). Several genes in this module were highest expressed in the stem. These genes formed a direct link between sugar sensing and nitrogen use, including malic enzyme homologs, methylmalonate semialdehyde dehydrogenase genes and spermidine synthase. Interestingly, module 6 was heavily enriched for genes involved in DNA replication, cell cycle, and division, as well as stress response. Finally, module 8 was enriched for cell-cell junction, plasmodesmata, and water channel activity. Overall, our results suggest that MIA biosynthesis is broadly transcriptionally active in *M. speciosa* young leaf cell types, in particular epidermis and mesophyll, and is coregulated with cell division, differentiation, and leaf development.

### MALDI Imaging Mass Spectrometry reveals broad spatial accumulation of MIAs in leaf and stem tissues of *M. speciosa*

Our snRNA-seq analysis revealed that, in *M. speciosa*, downstream MIA biosynthetic genes were expressed across multiple cell types rather than being confined to a single specialized cellular context such as idioblasts in *C. roseus*. To investigate whether the spatial distribution of MIAs reflects the cellular organization of MIA biosynthesis inferred from snRNA-seq, we complemented our snRNA-seq analysis with matrix-assisted laser desorption/ionization (MALDI) imaging mass spectrometry (MS), which enables *in situ* visualization of metabolites on young and mature leaves as well as stem tissues. The high abundance of MIAs, including the alkaloids detected at *m/z* 399.2294 (mitragynine/speciociliatine), *m/z* 369.2294 (corynantheidine), and *m/z* 397.2156 (paynantheine), enabled their detection in the three tissue types investigated herein (Fig. 6). Mitragynine was more abundant in the mature leaf, with broad expression across the mesophyll and epidermis, lower yet uniform accumulation across the juvenile leaf, and minor accumulation in the pith and cortex of the stem (Fig. 6A), consistent with our targeted metabolite data. Mitragynine and speciociliatine were distributed relatively homogeneously in both the young and mature leaf samples, supporting our snRNA-seq gene expression clusters. Corynantheidine was most abundant in young leaves, with the highest signal intensity throughout the epidermis and mesophyll, while signal intensity declined in vasculature (Fig. 6B). By comparison, alkaloid intensity in stem tissue samples was generally higher in the pith and cortex and relatively lower in the xylem/vascular bundle region of the tissue. These distributions align with previous imaging MS of kratom done only in stem (Wisanpitayakorn et al. 2025).

Mitragynine, speciogynine, mitraciliatine, and speciociliatine are isomers and thus cannot be differentiated by their mass (*m/z* 399.2290) alone. As such, the measured spatial distribution is a composite image of both isomers. Ion mobility was utilized to address this challenge by separating compounds based on their collisional cross sections (CCS), enabling the differentiation of isomers (Supplementary Fig. S19). This differentiation is important because the MIA isomer composition changes during leaf development. For example, speciociliatine is approximately two-fold more abundant than mitragynine in young leaves, whereas mitragynine becomes the predominant isomer in mature leaves (Fig 4A). Accordingly, the signal at *m/z* 399.2290 likely arises primarily from speciociliatine in young leaves and from mitragynine in mature leaves (Fig.4A, Fig. 6A, Supplementary Fig. S19). Note also that both mitraciliatine and speciogynine, although lower in concentration than the aforementioned isomers (Fig.4A), they are also present in both leaf types, which may be contributing to the overall distribution.

Paynantheine and isopaynantheine are also unresolved isomers at *m/z* 397.2156, therefore, the detected signal likely represents a mixture of both compounds. The combined paynantheine/isopaynantheine signal was most abundant in the young leaves relative to mature leaves and stems, exhibiting particularly high intensity surrounding the vasculature, the midrib (Fig. 6B). In mature leaf, the ion image revealed a non-uniform spatial distribution, with signal intensity concentrated along the leaf margins and reduced intensity within vasculature. In stems, signal was enriched in pith and cortex, with lower intensity in the vasculature. Metabolites matching mass transitions of oxidized mitragynine adducts (*m/z* 415.22) were broadly detected in mature leaf and in the pith and cortex of stem tissue but had minimal accumulation in young tissue. The signal for these metabolites likely contains several isomers, including 7-hydroxymitragynine, ciliaphylline, mitragynine-N-(4)-oxide, and speciociliatine-N-(4)-oxide. These metabolites were detected only at low levels in tissues accumulating high levels of mitragynine, suggesting that mitragynine may serve as their metabolic precursor (Fig. 6). Taken together, MALDI imaging MS analysis of all three tissue types suggests that the alkaloids are distributed throughout the plant.

**Fig. 6.**
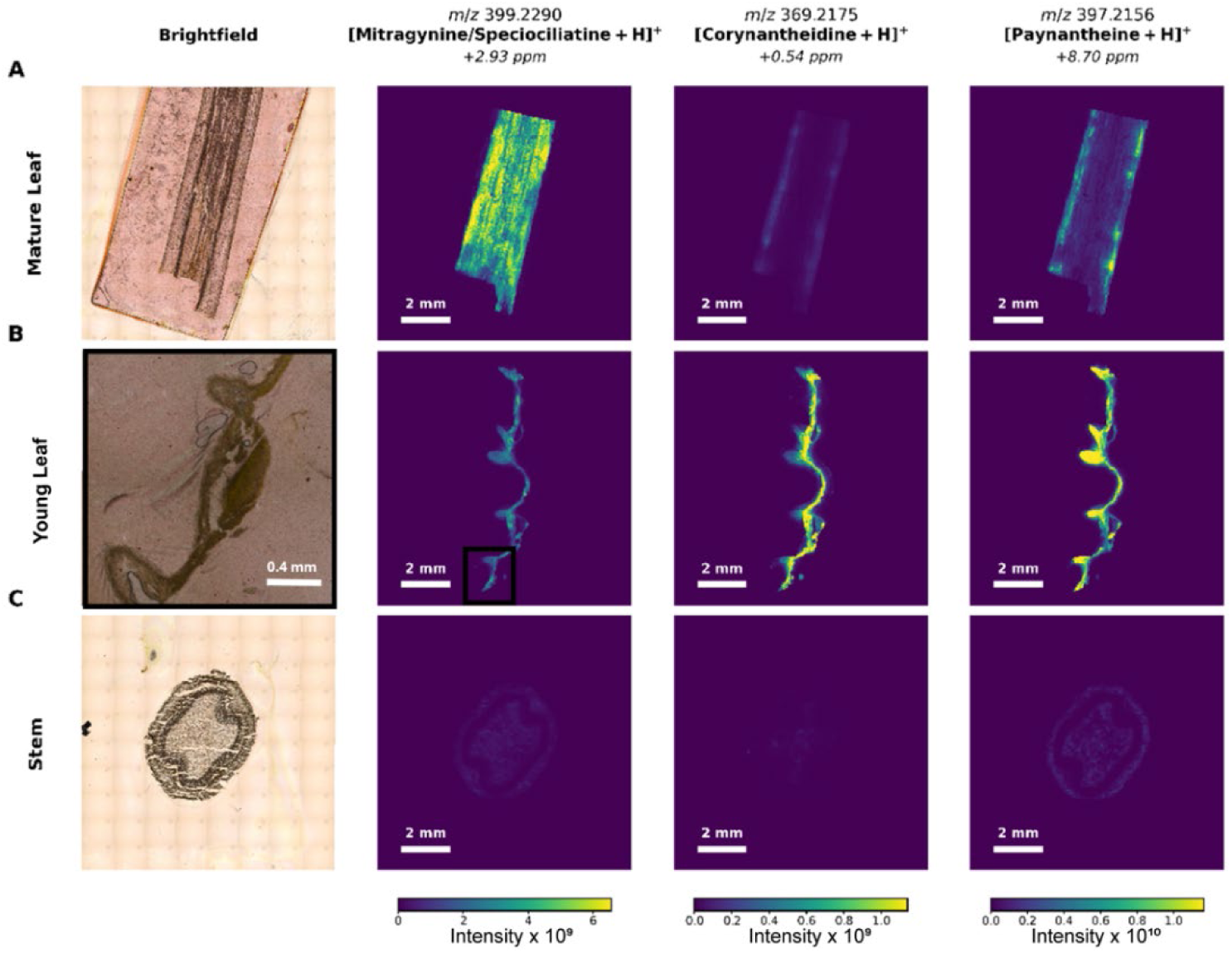
MALDI imaging MS analysis of *M. speciosa*. A) mature leaf, B) young leaf, and C) stem of *M. speciosa* showing spatial distributions of the pharmaceutical alkaloids including mitragynine and speciociliatine (the two isomers are indistinguishable here), corynantheidine, and paynantheine. Note that mitragynine is likely the predominant alkaloid in mature leaf tissue, while speciociliatine is the predominant alkaloid in the young leaf and stem tissue. Similarly, *m/z* 397.21 is comprised of both paynantheine and isopaynantheine. The microscopy image in B is magnified as indicated. Note that the intensity scale differs across metabolites.

### Gene regulatory network analysis reveals critical regulators of the iridoid/seco-iridoid pathway in *M. Speciosa*

Using the snRNA-seq dataset, we interrogated which TFs may be responsible for the cell type-specific expression of the MIA genes. A network connecting all genes predicted to be TFs with their potential targets was generated using MERLING-P-TFA. A connection between TF and target was considered only when it survived all tested combinations of parameters (see methods). This threshold was, by design, conservative and aimed at retaining only the strongest regulatory signals. Under this criteria, 76 TFs were predicted to regulate at least one target gene in the transcriptome (Supplementary Table S14). Of these, seven TFs were predicted to regulate one or more MIA biosynthetic genes, and 17 MIA genes had predicted regulators (Fig. 7).

**Fig. 7.**
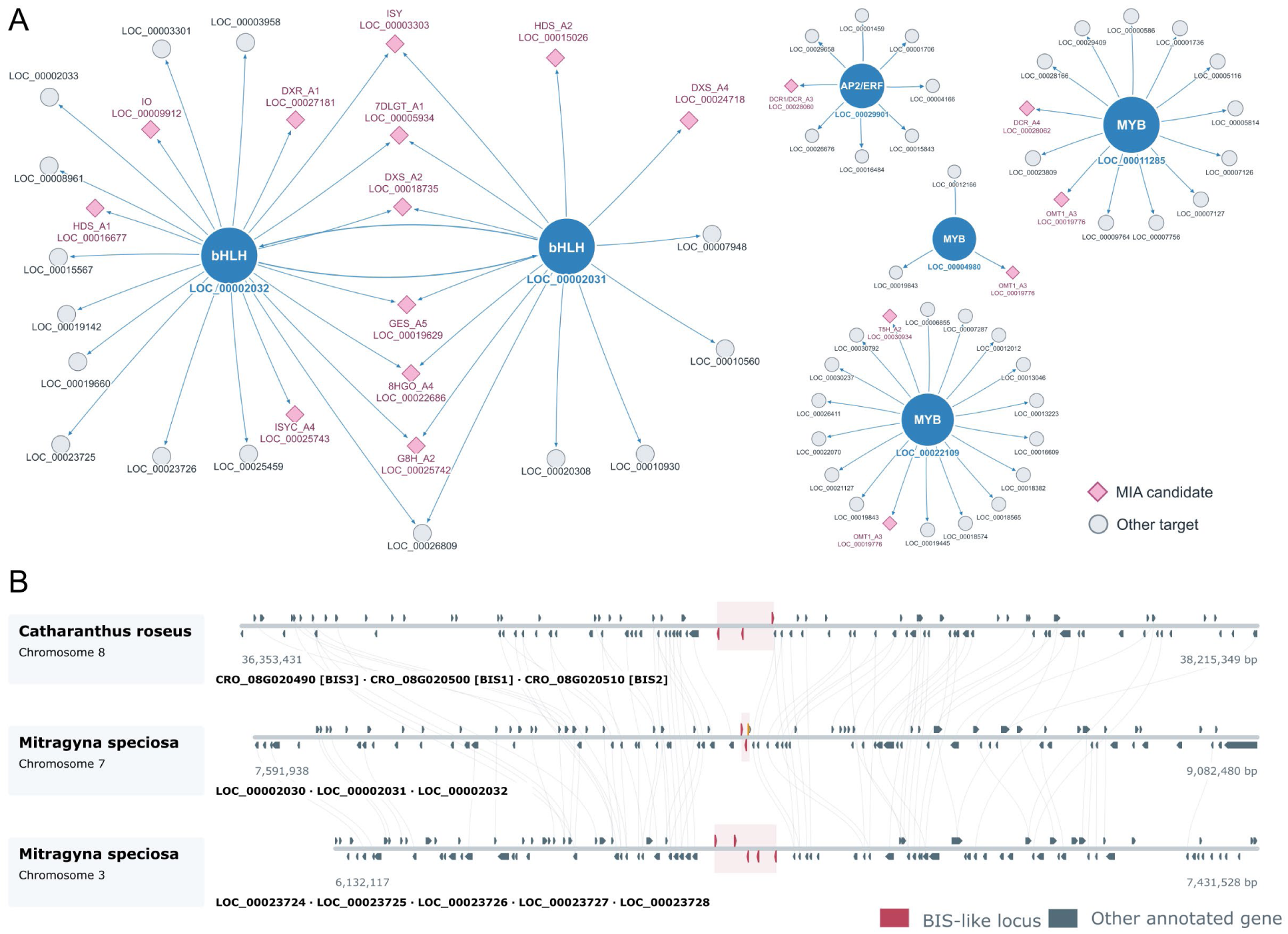
Gene regulatory network reveals *BIS*-like clusters of genes regulating the iridoid/seco-iridoid pathway in *M. Speciosa*. A) Gene regulatory networks showing the target genes of the seven transcription factors (TFs) predicted to regulate one or more MIA genes. Target genes that are part of the MIA pathway are highlighted in pink. Note that both bHLH TF genes are also predicted to target each other. B) The two TFs targeting the largest number of MIA genes are bHLH TF genes that belong to the same orthogroup as *BIS1*, as located in a cluster of *BIS*-like genes on chromosome 7. Syntenic comparison with *C. roseus* confirms that this cluster of *BIS*-like genes, highlighted in red, is in synteny with the region on chromosome 8 harboring *CrBIS3, CrBIS1*, and *CrBIS2*. However, we cannot specify the evolutionary history of those genes and did not resolve the synteny relationship between each *BIS*-like gene found in *M. speciosa* and *CrBIS1*, *CrBIS2*, and *CrBIS3*. Moreover, a second larger cluster of *BIS*-like genes in *M. speciosa* chromosome 3 is also in synteny with this region. The 50 genes upstream and downstream of the *BIS*-like cluster are shown for each species. Gray lines connect syntenic genes. LOC IDs and the corresponding gene IDs are provided in supplementary Table S5.

Two members of the basic Helix-Loop-Helix transcription factor family (bHLH), g008500 and g008499, were the TFs with the highest number of predicted MIA targets, ten and eight, respectively. Under closer inspection, all of their MIA targets were identified as components of the iridoid/seco-iridoid pathway (Fig. 7A). Orthology search (OrthoFinder v3.1) against *C. roseus* revealed that both genes are part of a single orthogroup containing 10 other bHLH TFs. Among this set of 12 bHLH TF genes, 3 from *C. roseus* and 9 from *M. speciosa*, is the bHLH TF Iridoid Synthesis 1 (*BIS1*), characterized as a major regulator of the iridoid/seco-iridoid pathway in *C. roseus* (Van Moerkercke et al. 2015). In *C. roseus*, *BIS1*, *BIS2*, and *BIS3* form a genomic cluster consistent with local gene duplication. *BIS2* and *BIS3* also encode TFs that regulate the iridoid branch of MIA biosynthesis (Van Moerkercke et al. 2016; Singh et al. 2021). Compellingly, eight of the nine identified *M. speciosa* genes in this orthogroup are also located in two clusters of locally duplicated *BIS*-like genes. Moreover, both clusters are syntenic to the region in *C. roseus* containing *BIS1*, *BIS2*, and *BIS3* (Fig. 7B). One of the clusters is in chromosome 3 and contains five *BIS*-like genes. The other cluster is located on chromosome 7 and has the two genes predicted as major regulators by the GRN analysis, g008500 and g008499, in addition to g008498 (Fig. 7B). Intriguingly, g008500 is a truncated version of a bHLH gene. It has lost the C-terminal ACT-like domain and has an altered bHLH, which preserves the DNA-binding region. Nonetheless, g008500 contains a complete 123-amino-acid open reading frame (ORF), and inspection of the bulk RNA-seq reads mapped to the region confirms that the gene model is correct. In addition, we detected a bHLH gene with the same 123-amino-acid-long ORF in *M. parvifolia*. Interaction analysis using AlphaFold 3 shows that the g008500-coded protein is still capable of forming dimers in the presence of DNA (ipTM= 0.46), and we expect it to be functional.

Interestingly, all nine bHLH TFs found in *BIS*-like containing clusters in *C. roseus* and *M. speciosa,* are expressed in the IPAP cells of leaves in both species (Supplementary Fig. S20). However, differences of expression suggest the possibility of diversification of their cis-regulatory elements, as well as the presence of a complex regulatory mechanism for the iridoid pathway, with redundancy and specialization of gene function, as described in *C. roseus* (Van Moerkercke et al. 2015; Van Moerkercke et al. 2016; Singh et al. 2021). Nonetheless, besides g008500 and g008499, no other bHLH were predicted to regulate any MIA genes in our GRN analysis. The other TFs predicted to target MIA genes are three MYB51-like genes, one Homeobox-leucine zipper, and one AP2/ERF-family transcription factor, most of which target downstream members of the MIA pathway (Fig. 7A).

### A multi-omics *Mitragyna* atlas provides the community with tools to interrogate the regulatory network controlling MIA production

In this study, we generated a variety of novel datasets in *M. speciosa* to enable system level investigation of the genomic features enabling MIA production. These include an improved genome assembly, a cell-type informed gene regulatory network, and metabolite and gene expression quantification across developmental stages. Recognizing the potential of those datasets to support the community in investigating questions beyond the scope of this study, we created an easy-to-use, self-contained, and publicly accessible web application that enables the use of those datasets (Fig. 8A), hosted at: https://01a19d62-3d74-cbff-ab12-2f91be8500dd.share.connect.posit.cloud/?private_link_token=siKvQ4WSouyJiAimIL3mkUqLsPxIbY19pOGtYiWA9x1Z56bnDjMmPwQc3xTj7PvH. This web application allows the investigation of the expression profile of any gene across tissues and developmental stages as well as at the single-cell level in young leaf (Fig. 8B - 8D). A user can also access and download the list of genes specifically expressed in each cluster of the study. For each of the 17 quantified metabolites, it is possible to visualize their content in the different tissues and developmental stages and contrast those values with the expression of genes of interest, identifying whether the expression of the genes correlates with metabolite levels. Finally, both gene co-expression networks and gene regulatory networks are available (Fig. 8C), allowing users to interrogate gene modules and explore the relationship between TFs and their targets. To ensure long-term storage and to allow users to run the application locally, a self-contained Docker image was deposited on FigShare (DOI 10.6084/m9.figshare.35054725). We expect this resource to prove useful for the community and intend to update it as new datasets become available for this species.

## DISCUSSION

### An ancient indolamine genomic neighborhood provides framework for an MIA biosynthetic gene cluster in divergent MIA producing species

In this study, we generated a comprehensive and integrated genomic, transcriptomic, and metabolomic resource for *Mitragyna speciosa* that provide new insights into MIA evolution and the developmental and cell-type-specific regulation of alkaloid biosynthesis. We present a high-quality, nearly telomere-to-telomere and near-gapless *de novo* genome assembly for *M. speciosa,* in conjunction with single-nuclei RNA-seq, bulk RNA-seq, and quantitative MIA profiling datasets. We evaluated the genomic organization of MIA biosynthetic genes and their homologs in the *M. speciosa* genome. MIA-associated genes were found to occur in physical clusters and tandem arrays throughout the *M. speciosa* genome (Supplemental Fig. 3), suggesting that local gene duplication and genomic colocalization have been important drivers of pathway evolution. While the well-established *TDC-STR-MATE* BGC (Franke et al. 2019; Li et al. 2023; Cuello et al. 2024; Hwang et al. 2025; Laforest et al. 2025; Hao et al. 2026) was present in the *M. speciosa* genome, the recently described MIA epimerization genes, *CO* and *DCR*, were not clustered in *M. speciosa*, in contrast to the clustered arrangement of analogous epimerization-related genes reported in Apocynaceae species (Hwang et al. 2025). This distinct genomic organization suggests that portions of the corynanthe-type alkaloid pathway may have evolved through lineage-specific rearrangements in the *Mitragyna* genus.

**Fig. 8.**
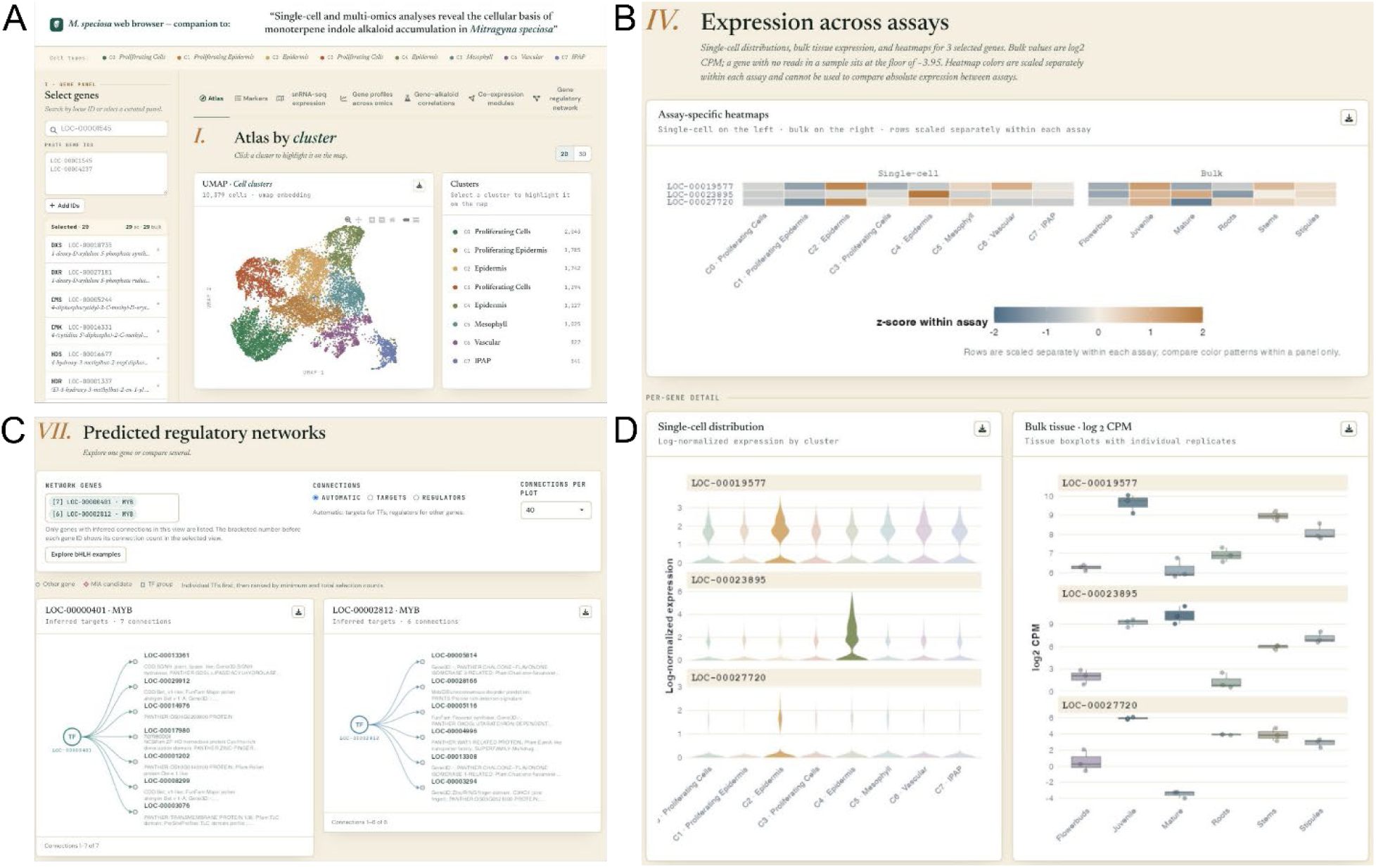
A web application containing the multi-omics *Mitragyna* atlas enables community exploration of the datasets in this study. A) The main page contains cell distribution and cell type identification of the juvenile snRNA-seq dataset and the navigation menu. B) – D) In the gene expression tab, it is possible to compare the expression profiles of genes across the snRNA-seq and the bulk RNA-seq datasets and across clusters and tissues. C) In the gene regulatory network tab, users can interrogate the inferred targets of their transcription factor of interest. Other tabs and tools are available in the web application, allowing more complex interrogations than shown in this representative image.

In addition, our analyses revealed that the canonical *TDC-STR-MATE* cluster forms part of a larger biosynthetic genomic neighborhood in *Mitragyna* containing *GES, 7DLH, LAMT, CYP450s* related to characterized MIA hydroxylases, and *OMTs,* which we designated as the “MIA” BGC. This region was highly syntenic between *M. speciosa* and *M. parvifolia*, broadly conserved within Gentianales, and partially syntenic with both *Camptotheca acuminata* and *Vitis vinifera* (Fig. 3). In the basal eudicot *V. vinifera*, we identified the melatonin biosynthetic genes *TDC* and *ASMT* in a region proximal to the *MATE* locus of the *STR* BGC. This genomic organization raises the possibility that an ancestral genomic neighborhood associated with indoleamine, or melatonin metabolism may have provided a framework for the emergence and expansion of specialized MIA biosynthetic pathways. Recent findings have illustrated a plausible mechanism for the recruitment of ASMT/OMT enzymes to MIA biosynthesis. An *OMT* cluster in *C. acuminata* orthologous to *VvASMT,* contains enzymes reported to methylate both MIA-related intermediates and flavonoids (Ruan et al. 2026). Similarly, *Cinchona pubescens serotonin O-methyltransferase* (*OMT1*) also exhibits substrate promiscuity and is capable of methylating hydroxy-MIA substrates (Lombe et al. 2025). Together, these observations support a model in which ancestral indoleamine-associated methyltransferases possess sufficient biochemical flexibility to accommodate emerging MIA substrates. Such catalytic promiscuity may have facilitated the duplication, recruitment, and subsequent neo-/sub functionalization of OMTs during evolution of MIA biosynthesis in eudicots.

This finding challenges the previous understanding that MIA biosynthesis evolved primarily through recruitment of *STR* into the *TDC-STR-MATE* BGC within Gentianales (Hwang et al. 2025). Instead, our results suggest that components of the pathway may have originated from a more ancient genomic neighborhood associated with indoleamine metabolism present in asterids, predating the emergence of the canonical Gentianales MIA cluster (Fig. 3). Subsequent recruitment of *STR, LAMT*, additional *CYP450s* and *OMTs* may therefore have converted an older metabolic neighborhood into the more specialized MIA BGC observed in extant Gentianales and partially conserved in asterids. This model simplifies the independent emergence of MIA biosynthesis in Cornales and Gentianales. Rather than assembling these pathways independently from dispersed genomic components, both lineages may have inherited a partially assembled and biochemically versatile genomic neighborhood that facilitated lineage-specific recruitment of downstream biosynthetic enzymes. In this context, differences in loganic acid metabolism, a major point of divergence between the Cornales and Gentianales MIA pathways, may have arisen through independent co-option of distinct enzymatic activities. Specifically, Gentianales specific recruitment of LAMT into MIA biosynthesis, together with independent co-option and specialization of *SLS/SLAS* and *STR/STRAS* orthologs, may have driven pathway divergence while retaining an underlying ancestral indoleamine/seco-iridoid metabolic framework (Yang et al. 2021). This suggests that MIA biosynthesis evolved through the modification of a shared biochemical and genomic foundation rather than through entirely independent pathway assembly in the two lineages.

Of the species sampled to evaluate the conservation of the MIA BGC, *Nothapodytes nimmoniana,* a camptothecin producing species of the order Icacinales and sister to lamiids (Godbole et al. 2023) lacked collinear MIA-related orthologs. However, some homologs were identified in other *N. nimmoniana* datasets and in related *Nothapodytes* species, suggesting that some apparent gene absences may reflect limitations in genome assembly or annotation rather than true evolutionary loss. Broader sampling within Icacinales will therefore be needed to resolve the evolutionary history of this region. The MIA BGC also differed substantially between the two *Mitragyna* subgenomes (Fig. 3). Evidence of a whole genome duplication event was retained in the *M. speciosa* genome, with two highly syntenic subgenomes. Together with k-mer based evidence supporting an AABB genome structure of *M. speciosa* (Supplementary Fig. 1) and *Mitragyna parvifolia* (Laforest et al. 2025), and the shared synonymous substitution rate (Ks) signatures reported across the Cinchonoideae subfamily (Du et al. 2025; Laforest et al. 2025), these lines of evidence support the hypothesis that an ancient allopolyploidization event occurred prior to the divergence of the Naucleeae lineage. Evidence of functional divergence between subgenomes existing prior to the divergence of the *Mitragyna* species was present in the MIA BGC, including subgenome specific duplications and reorganization of the STR cluster. Other differences included retention of additional *GES* copies, differential retention of tandem *OMT* duplicates, and subgenome-specific *CYP450* expansions (Supplementary Fig. S4-S8).

Overall, our results unveil a large BGC comprising colocalized MIA biosynthetic genes and support a model in which the modern MIA BGC arose through the progressive elaboration of an ancestral metabolic gene neighborhood conserved across eudicots. At the same time, the dispersed organization of genes such as *CO* and *DCR*, together with sub genome specific divergence of the MIA BGC in allotetraploid *Mitragyna* species, indicates that MIA pathway evolution has been shaped by both expansion and diversification of conserved clusters and the independent recruitment of unlinked enzymes. These processes have operated across multiple scales of genome evolution, including local segmental rearrangements and whole genome duplication events.

### Tissue-specific transcriptional regulation drives 3*R* MIA biosynthesis against an intrinsic 3*S* background

Our targeted MIA profiling identified a restricted accumulation of 3*R* methoxylated MIAs in roots suggesting that root MIA metabolism may be governed by mechanisms distinct from those operating in aerial tissues. Given that these compounds arise through epimerization of corynantheidine, such specificity implies downstream pathway selectivity, potentially involving enantioselective modification enzymes. Alternatively, the root alkaloid profile may result from selective transport and retention of specific MIA subclasses from aerial tissues. In the former case, such discriminatory capabilities would imply that methoxylation occurs after corynantheidine formation, and that methoxylation mechanisms may be enantioselective. The near absence of 9-hydroxycorynantheidine across tissues, with only trace accumulation detected in mature leaves, suggests rapid conversion of this putative precursor of methoxylated MIAs to a final *O*-methylated product. However, the detection of methoxylated upstream MIA intermediates (Appendix I) raises the possibility that 9-hydroxylation of corynantheidine is not the predominant route to methoxylated MIAs in *M. speciosa*. A similar pathway organization has been described in *Cinchona pubescens*, where 10-methoxylated MIAs originate from early pathway diversification at tryptamine level (Lombe et al. 2025; Lombe et al. 2026).

The broad distribution of MIAs in young leaves supports the view that developing foliage is a major site of alkaloid biosynthesis and diversification in *M. speciosa*. In contrast, the more restricted alkaloid profiles observed in other tissues suggest tissue-specific specialization in MIA metabolism, transport, or storage. Notably, the high accumulation of mitragynine and retention of a diverse alkaloid repertoire in stipules suggest that this specialized leaf appendage plays an important role in MIA production, sequestration, or both. Because stipules enclose and protect young developing leaves, enrichment of bioactive MIAs in this tissue likely serves as a chemical defense against herbivores and pathogens during early leaf development. Consistent with this hypothesis, based on our RNA-seq data the upregulation of UDP-glycosyltransferases, enzymes widely implicated in the biosynthesis and modification of defense-related specialized metabolites, further supports an integrated protective function for stipules that combines both chemical and physical defense of emerging foliage (Gharabli et al. 2023; McNutt and Whitaker 2026).

Despite the enrichment of 20*S*-methoxylated alkaloids in stipules, expression of *DCS1*, the characterized MDR responsible for 20*S* corynantheidine formation, was substantially reduced relative to young leaves. This disconnect between transcript abundance, and alkaloid accumulation suggests that additional, yet uncharacterized MDRs may contribute to 20*S* MIA biosynthesis in stipules. Similar transcript-metabolite incongruities observed in mature leaves and roots suggest that tissue-specific MIA profiles may not be determined solely by transcriptional regulation of the currently characterized MIA biosynthetic pathway, including metabolite transport, storage, and post-transcriptional or post-translational regulation. On the other hand, accumulation of 3*S* MIAs coincided with reduced *DCR1* expression despite sustained expression of the upstream epimerizing enzymes *CO1/2*, suggesting *DCR1* may be a key branch point governing the balance between 3*S* and 3*R* alkaloid formation.

Overall, we show that MIA biosynthesis and accumulation are regulated in a complex, developmentally defined, and tissue-specific manner. The high accumulation of early MIA precursors in tissues with low expression of characterized biosynthetic genes suggests that there may be active non-corynantheidine type MIAs accumulating in tissues which were not captured by targeted metabolite analysis. In line with this, feeding experiments demonstrated conversion of d5-malonyl-corynantheol to d5-cinchonium in *M. speciosa*, (Lombe et al. 2026) providing evidence for late-stage MIA biosynthesis and diversification highlighting a broader metabolic capacity than currently represented by the known corynantheidine-derived MIA pathway. Future work focusing on broadening our view on the full metabolic capabilities of *M. speciosa* is necessary to provide a comprehensive understanding of the diverse biosynthetic processes occurring across tissues.

### Idioblast-specific MIA sequestration may have evolved after the divergence of Apocynaceae from the basal Rubiaceae

Integrating metabolite imaging with snRNA-seq allowed us to determine sites of MIA accumulation and thereby predict locations of biosynthetic activity. Given the fact that the MIA-producing species of Gentianales are poorly sampled, it is unclear whether a generalized or specified sequestration of MIAs is ancestral, if both emerged as the result of differences in ecological pressures, or if differences in metabolite toxicity influence the scale of sequestration. Recently, MIA biosynthesis has been shown to occur primarily in epidermal and mesophyll cells in multiple Gentianales species, with cell level compartmentalization of late MIA biosynthetic products occurring in idioblasts in *C. roseus* (Li et al., 2023) and idioblasts and atrichoblasts in *Tabernanthe iboga* (Kang et al. 2026). However, we provide complementary evidence from MALDI-imaging MS and snRNA-seq indicating that *M. specios*a exhibits a more generalized tissue-wide distribution of its major MIAs. Similar observations in *C. pubescens* and *Ophipprhizza pumila* also revealed broadly distributed MIA biosynthetic gene expression with limited evidence for the pronounced cellular specialization observed in *C. roseus* (Hao et al. 2026; Lombe et al. 2026). Collectively, these findings suggest that a generalized, developmentally regulated, and tissue-specific organization of MIA biosynthesis is conserved between Rubiaceae species (Hao et al. 2026; Lombe et al. 2026). Interestingly, MALDI-imaging MS revealed contrasting spatial distributions among individual MIAs *in M. speciosa*, with some MIAs enriched in leaf surfaces while others were broadly distributed throughout the leaf. For example, paynantheine distribution varied across tissue type, where in young leaves there appears to be a high concentration in the vasculature, while in stems, there is little to no accumulation in vascular bundles. Similarly, neither mitragynine nor corynantheidine have accumulation in the vascular bundles of stems, potentially indicating minimal transport of major MIAs through the plant following tissue maturity. In mature leaves, there is a distinct accumulation of paynantheine and corynantheidine in the epidermal tissue, while mitragynine remains dispersed throughout the entire leaf, though it is unclear what drives the unequal distribution of paynantheine and corynantheidine within mature leaf tissue. However, the most abundant MIA, mitragynine, exhibited a broad distribution throughout the leaf consistent with the relatively diffused spatial organization of transcription of MIA metabolism biosynthetic genes observed in snRNA-seq datasets *M. speciosa.* Collectively, these spatial patterns indicate that MIA accumulation in *M. speciosa* is organized in a metabolite-specific manner, with individual MIAs ranging from broadly distributed to surface-enriched localization.

In Apocynaceae species, late-stage MIAs are not uniformly distributed throughout tissues but are preferentially accumulated in specialized idioblast cells. These cells function as dedicated storage sites for toxic alkaloids, spatially separating specialized metabolites while providing an effective chemical defense against herbivores and pathogens. In *Catharanthus roseus*, for example, several late-stage MIAs accumulate in idioblasts and laticifers despite biosynthesis occurring in multiple distinct cell types, reflecting extensive metabolite transport and cellular compartmentalization. Such highly specialized alkaloid sequestration systems are thought to contribute to both regulation of MIA metabolism and the prevention of self-toxicity. Notably, the bisindole alkaloids vincristine and vinblastine in *C. roseus*, which are derived from catharanthine and vindoline, exhibit pronounced cellular compartmentalization. Catharanthine is hypothesized to be transported from the leaf epidermis to idioblasts, whereas vindoline biosynthesis occurs in idioblast/laticifer cells (Roepke et al. 2010; Li et al. 2023). Although relatively low amounts of vincristine and vinblastine are found in *C. roseus*, they accumulate at exceptionally high (millimolar) concentrations in idioblasts (Li et al. 2023). Taken together, this suggests the need to sustain efficient metabolic flux may have been a particularly important selective pressure leading to the sequestration of MIA. Alternatively, it may serve to sequester highly potent and toxic MIAs, as vinca alkaloids have been shown to inhibit seed germination and vincristine and vinblastine are capable of inhibiting cell division in non-idioblast cells (Hillmann and Ruthmann 1982; Mohsenzadeh and Behzadi 2018). Importantly, these two functions are not mutually exclusive and may both have contributed to the evolution of specialized MIA-producing cells. While MIA biosynthetic genes did not exhibit spatial sequestration in *M. speciosa*, development and 3R MIA biosynthesis remained linked at the cellular level, with the epimerization genes being preferentially expressed in a cluster identified as proliferating epidermis (Cluster 1). There is a well-established spatial and developmental correlation between development and 3*S*/3*R* MIA profile in *Mitragyna speciosa* (Laforest et al. 2023; Ransden et al. 2026). Given that young leaves are a major site of 3*R* MIA accumulation, this finding suggests that proliferating epidermal cells are a major site of 3*R* MIA production during early leaf development.

### Gene regulatory network analysis reveals conserved and novel regulators of MIA biosynthesis

Analysis of gene co-expression networks revealed that most MIA biosynthetic genes and known MIA-regulating TFs were coregulated within module 1, which was enriched for genes associated with plant growth and development, phenylpropanoid metabolism, and cell wall biogenesis and remodeling. These relationships suggest that general MIA biosynthesis is integrated into a broader developmental program coordinating growth, environmental adaptation, and specialized metabolism. In contrast, *DCR1* clustered within a distinct module enriched for DNA replication, cell division, and stress-response processes (module 6), supporting a developmental component specific to 3*R* MIA biosynthesis. Their preferential expression in young leaves, particularly in proliferating cells, is consistent with the defensive role of 3*R* MIAs during early leaf development, potentially contributing to the protection of rapidly growing tissues prior to the establishment of mature structural defenses (Kaur et al. 2022). A third coexpression module (module 5), enriched in central carbon metabolism and terpene/iridoid biosynthesis, showed preferential expression in IPAP cells. Given the role of phloem parenchyma as a major hub for carbon and nitrogen metabolism (Andriunas et al. 2013; Kim et al. 2021),this association suggests that seco-iridoid biosynthesis is closely coordinated with primary metabolic activity and carbon-nitrogen availability. Collectively, these findings suggest that MIA biosynthesis is partitioned into three interconnected yet distinct transcriptional programs: upstream seco-iridoid biosynthesis linked to primary carbon and nitrogen metabolism in IPAP cells; core MIA biosynthesis coordinated with growth, development, and specialized metabolism; and 3*R* MIA biosynthesis associated with cell proliferation and early leaf development. This regulatory organization highlights how distinct stages of the MIA pathway are transcriptionally coordinated with the metabolic and developmental functions of the cells in which they operate.

To evaluate the capability of our snRNA-seq dataset to recover gene regulatory relationships, we constructed a gene regulatory network from the snRNA-seq dataset generated in this study. This network successfully recovered two *BIS*-like transcription factors homologous to the well-characterized *Catharanthus roseus* BIS regulators, which directly regulate seco-iridoid biosynthetic genes (Van Moerkercke et al. 2015; Van Moerkercke et al. 2016; Singh et al. 2021; Li, Colinas, et al. 2025). The independent recovery of these established regulators provides validation of the network and demonstrates its ability to capture meaningful regulatory relationships. Interestingly, one BIS homolog (*g008500*) encoded a truncated protein; however, conservation of a homologous ORF in *M. parvifolia* and AlphaFold3 predictions supporting DNA-bound dimer formation suggest that this variant may nevertheless retain biological function. Notably, module 6 contained an AP2/ERF transcription factor most closely related to tobacco *ERF1*, *Arabidopsis RAP2.3*, and tomato *ERF.C3*, TFs implicated in jasmonate- and ethylene-responsive signaling (Du et al. 2017; León et al. 2020; Xiong et al. 2026). Although this regulator does not cluster with the canonical ORCA family of AP2/ERF factors that control MIA biosynthesis in *C. roseus*, its predicted regulation by ethylene signaling components*EIN2* and *EIN3/EIL1* suggests it may participate in a related regulatory network. Given that *EIN3* positively regulates *ORCA3* expression while repressing negative regulators of MIA biosynthesis in *C. roseus* (Deng et al. 2025), this AP2/ERF factor may represent a distinct hormone-responsive regulatory node contributing to the control of specialized branches of MIA metabolism in *M. speciosa*.

Ultimately, by integrating high-quality genomics, bulk and single-nucleus transcriptomics, metabolomics, MALDI mass spectrometry imaging, and gene regulatory network analyses, we provide a comprehensive resource for investigating the biosynthesis, regulation, and evolution of MIAs in *M. speciosa* and other MIA producing species. These datasets establish a foundation for identifying the elusive pathway steps of the >50 unknown pharmaceutical MIAs in *M. speciosa* and other related MIAs in other species, discovering previously uncharacterized MIA scaffolds, and enabling future metabolic engineering and pathway optimization efforts both *in planta* and in heterologous systems.

## MATERIALS AND METHODS

### Plant material

*Mitragyna speciosa* cv. 1 was acquired as cuttings from the University of Florida Mid-Florida Research and Education Center (Apopka, Florida). Cuttings were grown in PRO-MIX BX (Premier Tech Horticulture, Quakertown, PA, USA) in a greenhouse under an average temperature of 24 °C as described in (Laforest et al. 2023). Propagation was done by dipping stems into Dip’N Grow rooting solution (Clackamas, OR, USA) at a 5× dilution as per manufacturer recommendations and placing them in a mixture of 50% perlite and 50% vermiculite in a mist house set to 5 seconds of misting every 5 min with high relative humidity (>50%). Established (4– 6 weeks) propagules were transplanted into 4-inch pots containing PRO-MIX BX and moved to a greenhouse maintained under the above-mentioned conditions. Fertilizer was applied by fertigation (100 ppm: Peters Professional 20–10–20), and plants were irrigated daily. For RNA extraction and metabolite analyses, young leaves (juvenile stage 1), and mature leaves as previously defined (Laforest et al. 2023), stems, roots, and stipules were collected and flash-frozen in liquid nitrogen, ground, and half of the tissue lyophilized before storage at -80°C until further use. To obtain samples for snRNA-seq, four-year-old propagules of the previously described *Mitragyna speciosa* cv. 1 were used and grown under similar conditions, except under a shade net over the greenhouse that is whitewashed to reduce the light intensity. Controlled-release fertilizer (Osmocote 14-14-14) was applied topically to the soil every three months. Young leaves (juvenile stage 1), as defined in (Laforest et al. 2023), were collected over a period of two months and flash-frozen in liquid nitrogen before storage at -80 ^°^C.

### DNA extraction and sequencing

High-molecular-weight (HMW) genomic DNA was extracted from the fresh young leaves of *Mitragyna speciosa* cv1 using a modified SDS extraction protocol as described in (Laforest et al. 2025). Briefly, nuclei were extracted from young leaf tissue, followed by SDS extraction and precipitation of DNA with isopropanol and a salt wash of 5M NaCl to ensure removal of contaminants. DNA quality and size were confirmed by Qubit 4 Fluorometer (ThermoFisher Scientific, MA, USA) and TapeStation (Agilent, CA, USA). DNA fragments were sheared to achieve a range of 6 to 20 kb fragments using g-TUBE (Covaris, MA, USA), followed by size selection (>10 kb) using the SRE-XS kit (PacBio, USA). Library preparation was performed using the NEBNext companion module for ONT ligation sequencing and ONT ligation sequencing kit V14 (Oxford Nanopore Technologies, UK). Long-read whole-genome sequencing was performed on the Oxford Nanopore PromethION-24 (Oxford Nanopore Technologies Ltd, Oxford, United Kingdom) at the University of Florida Interdisciplinary Center for Biotechnology Research NextGen DNA sequencing core facility (RRID:SCR_019152). Simplex basecalling from ONT raw data was done using the sup basecalling model of Dorado v 0.9.6 (https://github.com/nanoporetech/dorado). A short-read library was prepared from the same HMW DNA extracted for long-read sequencing. DNA samples were fragmented to 300 to 400 bp using the Covaris E220 Focused-ultrasonicator (Covaris, Cat. No. 500239), as per the manufacturer’s instructions, followed by AMPure magnetic bead cleanup (Beckman Coulter, Cat. No. A63881). The sequencing library was constructed using the NEBNext UltraTM II DNA Library Prep for Illumina (Cat. No. E7645S) and barcoded using the NEBNext Unique Dual Index Oligos kit (Cat. No. E6440S), then cleaned, quantified, and sized on the Agilent TapeStation (DNA5000 Screen Tape). Finally, sequencing was carried out on the Illumina NovaSeq X platform to 20 to 30 million reads (2 × 150 nt). Chromosome conformation capture and sequencing (Hi-C) was performed by CD Genomics (Shirley, New York, USA) using frozen young leaves. Briefly, the *Mitragyna speciosa* sample was cross-linked, chromatin DNA was subject to restriction enzyme digestion, biotinylated, and ligated as optimized for plants (Padmarasu et al. 2019). The resulting Hi-C library was quantified and sequenced on the Illumina Novaseq platform by CD Genomics (Shirley, New York, USA).

### Bulk RNA extraction and sequencing

High-quality total RNA was isolated from two leaf developmental stages and roots for two years (2022 and 2024), and from stems, flower buds, and stipules in 3 biological replicates using the CTAB RNA extraction protocol as previously described (Brose et al. 2021; Schotte et al. 2023; Laforest et al. 2025). For samples extracted in 2022, quality assessment and RNA sequencing was performed by Genewiz (South Plainfield, NJ, USA). For samples collected in 2024, RNA integrity and quantity were assessed using the RNA 6,000 Nano kit (Bioanalyzer 2100) and Qubit 4 Fluorometer (Life Technologies). Library construction and sequencing were performed at the UF ICBR Gene Expression and Genotyping Core facility (RRID: SCR_019145) and NextGen DNA sequencing core facility (RRID: SCR_019152), respectively. NEBNext Poly(A) mRNA magnetic isolation module (New England Biolabs, catalog #E7490) and the NEBNext Ultra II Directional RNA library prep kit (New England Biolabs, catalog #E7760) were used for library construction with 400 ng RNA per sample for library preparation, fragmentation, adaptor ligation, and library amplification. Libraries were pooled in equal concentration and sequenced on an Illumina NovaSeq X Plus (2 × 150 nt).

### Genome profiling, assembly, and annotation

Genome profiling was carried out using genomescope2 v2.0 and smudgeplot v0.5.4 (Ranallo-Benavidez et al. 2020), with a FastK database generated from the Dorado sup model base called long reads. The formula N = k/C was used for manual genome size estimation, where N is the haploid genome size, k is the total number of K-mers, and C is the estimated coverage of the haploid genome (1n). The *Mitragyna speciosa* genome was assembled using hifiasm v 0.25.0 using the -ont option with Hi-C reads integrated during the assembly process (Cheng et al. 2021; Cheng et al. 2022; Cheng et al. 2024). Using the primary assembly, polishing was carried out with Illumina short reads (Supplementary Table S1) using Pilon v.1.24 (Walker et al. 2014) and screened for contaminants using the NCBI ncbi-fcs/0.5.4 tool (Astashyn et al. 2024). Hi-C reads were then mapped onto the draft genome using bwa v0.7.17 (Li and Durbin 2009) following the Phase pipeline, and scaffolding was done using YAHS v1.2.2 (Zhou et al. 2023) with default parameters. Manual curation was carried out using the GUI JuiceBox (Durand et al. 2016). Repetitive elements in the final *M. speciosa 3.0* genome assembly were identified and annotated de novo using EDTA v 1.9 (Ou et al. 2019) and soft masked. Assembly quality was assessed using BUSCO v6.0.0 with the embryophyta v10 orthologue database (Simão et al. 2015)and the LTR Assembly Index (LAI,(Ou et al. 2019)).

Gene annotation was performed using transcript evidence (RNA-seq) from the 6 tissue types described above, as well as protein evidence from the embryophyta Orthologue database v10 (Kriventseva et al. 2019). Both datasets were provided as evidence for the Braker3 v3.0.8 gene model prediction (Gabriel et al. 2024). To model 3 and 5 prime untranslated regions (UTRs), the annotation was curated using Eviann v2.0.5 (Zimin et al. 2026), using as input transcript evidence (RNA-seq) and the set of NCBI curated Rubiaceae proteins (Taxid: 24966) as evidence. Final protein models were functionally annotated using InterProScan v5.75-106.0 and eggNOG-mapper v2.1.15 (Jones et al. 2014; Cantalapiedra et al. 2021). A GO-annotated database was generated using AnnotationForge v1.46.0 (Carlson et al. 2026 Apr 28) and the eggNOG-mapper GO terms, generating the package org.Mspeciosa.eg.db (link to repository or add Supplementary file number), which was used for GO term enrichment analysis with the ClusterProfiler v4.12.6. Synteny analysis within the genome assembly was carried out using mcscanX v20130328 with an all vs all protein blast (ncbi-blast v.2.15.0) of the *M. speciosa* 3.0 proteome against itself, following default guidelines (Wang et al. 2012). Microsynteny was tested using the JCVI v 1.2.10 McScan (Tang et al. 2024), and the proteomes of *C. roseus* (Li et al. 2023; Li, Colinas, et al. 2025), *C. calayasa* (Du et al. 2025) and *M. parvifolia* (Laforest et al. 2025) were selected for comparison within Gentianales, with the proteomes of *Camptotheca accuminata* (Kang et al. 2021) and *Vitis vinifera* (GCF_030704535.1) serving as MIA producing and non-producing representatives respectively. The *M. specios*a v 3 and *M. parvifolia* proteomes were partitioned by subgenome to avoid paralog competition for the best reciprocal BLAST hits. MIA genes were annotated by sequence similarity to known MIA genes in the model species *Catharanthus roseus*, in the closely related *Cinchona pubescens,* or previously reported and characterized *M. speciosa* genes. These included *STR, SDG, DCS, HYC3R, GS, Redox1/2, SAT, DPAS, CS, TS, T3R THAS2, HYS,* (all of which were termed MDRs*), CO, DCR*, and *SAS* (Supplementary Table S7). The top 5 BLASTp hits from each search were arranged by chromosomal position in the *M. speciosa* assembly and renamed A1-A5.

### Bulk RNA-seq data analysis

The quality of the reads obtained from sequencing was evaluated using FastQC v 0.11.9 (Simon 2010) and MultiQC (Ewels et al. 2016). Adaptors and low-quality reads were trimmed and filtered using Trimmomatic v0.36 (Bolger et al. 2014). High-quality (QC > 30) and paired reads were aligned to the *M. speciosa* genome using HISAT2 v 2.2.1 (Kim et al. 2019). Transcript abundance was estimated using htseq-count v 2.0.0 (Anders et al. 2015). Samples collected in 2022 were utilized to support annotation, and samples collected in 2024 were utilized for gene expression analysis. Replicate homogeneity was checked using a multidimensional scaling analysis with the R package edgeR v3.36.0. Transcripts across samples were normalized using TMM normalization to control variations in library size. Samples were compared pairwise for differential expression using edgeR (Robinson et al. 2010). Genes with a log_2_-fold change of ±1 and FDR-adjusted *p*-value < 0.05 were defined as differentially expressed genes (DEGs). GO enrichment analysis was performed with clusterprofiler (Yu et al. 2012) using the package org.Mspeciosa.eg.db.

### Nuclei isolation and snRNA-seq library preparation

Frozen young (juvenile <4 cm) leaf tissue samples collected in liquid nitrogen and stored at -80°C were sent on dry ice to SolusCell (Alachua, FL, USA) for nuclei extraction, library preparation, and sequencing. Nuclei isolation and single-nuclei RNA libraries were generated and sequenced by SolusCell (Alachua, FL, USA) using methods optimized for plant tissues. Briefly, nuclei were isolated from flash-frozen tissue as described previously (Conde et al. 2021), then purified using SolusCell’s proprietary methods. Approximately 50,000 high-quality nuclei were used to generate the snRNA-seq library using the GEXSCOPE Single Nucleus RNA library Kit protocol (Singleron Biotechnologies, Cologne, Germany). The resulting barcoded cDNA library was sequenced on an Illumina NovaSeq X platform, following the recommended cycles. These services were performed on a fee-for-service basis.

### snRNA-seq data processing

The snRNA-seq reads were processed using Celescope (https://github.com/singleron-RD/CeleScope; Singleron Biotechnologies), using the *M. speciosa* assembly produced in this study as the reference. The resulting filtered count matrix was loaded into the R package Seurat (Hao et al. 2024) for quality control and downstream analysis. To select for high-quality nuclei, we remove nuclei with fewer than 1,200 genes per cell. Potential doublets were predicted and removed with scDblFinder (Germain et al. 2022). Next, unsupervised clustering (Louvain) was performed in Seurat using a parameter sweep on both the number of nearest neighbors (k.param from 15 to 25) and the resolution (0.1 to 2.1, increments of 0.1) to identify cell clusters. For each clustering parameter combination, the mean silhouette score and the modularity were recorded. After evaluating these metrics and investigating the expression profiles of known cell-type-specific marker genes, we adopted the clusters produced using 24 nearest neighbors and a resolution of 0.3. Known cell-type-specific marker genes and genes involved in alkaloid biosynthesis pathways were curated from the literature and from the PCMDB database (Jin et al. 2021) and used to assign cell types to each cluster. Seurat’s implementation of the Wilcoxon rank-sum test was used to identify genes specifically expressed in each cluster, using default parameters (lfc ≥ 0.25, *p*-value adjusted

≤ 0.05, and expressed in at least 10% of the cells in the cluster). The list of known marker genes utilized for annotation, the cell types in which they are expressed, and the source of that information is described in Supplementary Table S11.

### High-dimensional weighted gene correlation network analysis (hdWGCNA)

Co-expression network analysis was performed in the clustered dataset employing the hdWGCNA R package (Morabito et al. 2023), an adaptation of the original WGCNA method (Langfelder and Horvath 2008). Genes that were expressed in at least 5% of all cells in the dataset were included in the analysis. Cells of similar transcriptomic profiles were combined into metacells via the k-Nearest Neighbors (KNN) algorithm with a k value of 25 and a maximum overlap of 10 cells between metacells. A signed co-expression network was then generated utilizing a soft-thresholding power of 6. For each detected module, the eigengene-based connectivity (kME) was calculated using Pearson’s correlation to quantify the connectivity of each gene within its module. Genes that did not cluster into any co-expression module were assigned to the “grey” module.

### Gene Regulatory Network analysis

To identify potential regulators of the MIA biosynthetic pathway, we first produced a gene regulatory network connecting all TFs to their potential targets using MERLIN-P-TFA (Roy et al. 2013; Siahpirani et al. 2025). Genes identified as TFs were scanned to confirm that they have a matching predicted DNA-binding domain. Next, the promoters, defined as 2 kb upstream of the transcription start site, of all genes were scanned using FIMO v5.5.9 (Grant et al. 2011) and Cluster-Buster (commit 06fee8b) (Frith et al. 2003) to identify the presence of any of the 927 TF-binding profiles described in the (Ovek Baydar et al. 2026) nonredundant plant collection.

MERLIN-P-TFA networks were inferred for four NCA regularization values (λ = 0, 0.005, 0.02, and 0.1). For each λ, 50 subsamples of the pseudobulks were used, for a total of 400 networks. A TF-target connection was considered valid when present in at least 40 of the 50 samplings, and robust when valid at all NCA regularization values.

### Gene ontology enrichment analysis

Gene Ontology (GO) terms were assigned to each protein sequence predicted for the assembly using eggNOG-mapper v2.1.13 (Cantalapiedra et al. 2021) and InterProScan v5.75-106.0 (Jones et al. 2014). GO terms from eggNOG-mapper and InterProScan were merged at the gene level. For each hdGCNA module, GO term enrichment analysis was executed using GOATOOLS v1.3.11 (Klopfenstein et al. 2018), Fisher’s exact test, and Benjamini-Hochberg FDR (BH-FDR) correction. GO terms with BH-FDR < 0.05 were considered significant. For each enrichment test, the background was set as the 24,690 genes containing annotated GO terms.

### Chemical reagents

The standard for strictosidine was gifted by Dr. Yi Tang at UCLA, which was isolated as described in (Misa et al. 2022). In-house isolation and purification from dried *M. speciosa* leaves to produce standards for mitragynine, speciogynine, speciociliatine, mitraciliatine, paynantheine, isopaynantheine, corynantheidine, isocorynantheidine, corynoxine, corynoxine-B, and speciofoline were completed at the University of Florida (Sharma et al. 2019). The semi-synthesis of 7-hydroxymitragynine and 9-OH corynantheidine was done following the methods described in (Chiang et al. 2024). Hirsutine was purchased from Sigma-Aldrich (SML3507). The linearity range of all alkaloids was 0.5-200 ng/mL, excluding strictosidine, which was 10-2000 ng/mL. 5-hydroxytryptamine was purchased from Sigma-Aldrich (#14927).

### Targeted MIA extraction and quantitation

MIA extractions were performed as previously optimized (Laforest et al. 2023). 50 mg of frozen ground tissue from three biological replicates of stem, stipule, flower, root, and young and mature leaf tissue were sonicated for 90 min in 1 mL 95% ethanol. The crude extract was centrifuged at 4000 rpm for 5 min to pellet solid material. The supernatant was separated from solid material by pipetting and filtered via syringe filter (0.2 mm pore; Sigma Aldrich). This process was repeated two times per sample. Filtrates of each repetition were pooled, and solvent was removed via a nitrogen line evaporator at 37°C. Extracts were then lyophilized to complete dryness with a benchtop freeze dryer for 24h at ∼0.5mbar and -90°C. Dried alkaloid extracts were precisely weighed, and 2-3mg of crude products were used for targeted identification and quantitation.

Seventeen targeted MIAs were identified and quantified utilizing a Waters Acquity Class I ultraperformance liquid chromatography (UPLC) system paired with a XevoTQ-S Micro triple quadrupole mass spectrometer (Milford, MA, USA) using an Acquity BEH C18 column (1.7 μm, 2.1 × 100 mm) (Sharma et al. 2019; Laforest et al. 2023). Samples were processed and diluted as described in (Sharma et al. 2019), with 2mL of crude extract in a methanol-water suspension (50:50, %v/v) injected for chromatographic separation using the system described above, with an aqueous ammonium acetate buffer (2.5 mM, pH 3.5) (A) and acetonitrile (B) as mobile phase flowing at 0.35 mL min^−1^ (Sharma et al. 2019). Data acquisition and analysis were performed using MassLynx XS version 4.1. The MRM method with electron spray ionization operating in positive ionization mode was used for analyte detection, with the transitions monitored as described in (Sharma et al. 2019; Laforest et al. 2025).

### MALDI imaging mass spectrometry analysis of plant tissue

Young kratom leaf, mature kratom leaf, and stem tissue samples were collected, kept hydrated on ice, and stored at 4°C until use. Fresh samples were embedded in a 25x20x5 mm cryo-mold (Electron Microscopy Sciences) using Optimal Cutting Temperature Compound (OCT) as an embedding medium, which allows samples to be frozen in solution at -25°C. These samples were stored at -80°C until cryosectioning. Samples were removed and placed at -25°C for 24 hours prior to sectioning. The adhesive side of cryocompatible clear adhesive tape (Electron Microscopy Sciences) was placed onto a trimmed embedded sample, and the tissue and tape were sectioned at 25 μm using a cryomicrotome (Thermofisher CryoStar NX70). The sample was placed onto indium tin oxide (ITO)-coated slides with the sample facing upwards and thaw-mounted onto the slide, which enables the melted OCT to mount the sample to the slide. These slides are stored at - 20°C. Prior to matrix application, slides were removed from the freezer and stored in a room temperature desiccator for ∼30 minutes. A matrix-assisted laser desorption/ionization (MALDI) matrix layer was then applied using custom-built sublimation apparatus(Hankin et al. 2007). 2,5-dihydroxybenzoic acid (DHB) was used as a matrix and was applied to the slide for 5 minutes at a pressure of 12 mTorr, resulting in approximately 1.2 grams of matrix applied to each slide. Post-matrix application, slides were stored in the desiccator at room temperature. Immediately prior to analysis, 1 μL of red phosphorus was spotted onto the slide for mass calibration.

A Fourier transform ion cyclotron resonance (FT-ICR) mass spectrometer (Bruker Daltonics 7T solariX) was used to analyze the samples and acquire ion images using a 50 μm stage raster step size, 200 laser shots per pixel, and 45% laser power. Data collection was done in positive ion mode with a mass range of *m/z* 200-1000, using a 128k data file size, resulting in an FID of 0.1507 s and a mass resolving power of ∼22,000 at *m/z* 399.2290. The resulting data were analyzed using flexImaging (Bruker Daltonics), and MIA alkaloid figures were generated using Python. A trapped ion mobility quadrupole time-of-flight mass spectrometer (Bruker Daltonics timsTOF flex) was also utilized to separate alkaloid isomers on the basis of their collisional cross sections (CCS). Here, 100 μM alkaloid standards dissolved in 100% MeOH were mixed in equal volume with 7 mg/mL α-cyano-4-hydroxycinnamic acid (CHCA) matrix dissolved in 50% acetonitrile with 0.1% formic acid. 1 µL aliquots of these samples are applied to a stainless steel MALDI target plate via the dried droplet method for analysis. Tissue sections are prepared as previously discussed using sublimation to apply a DHB matrix coating. Ion images were acquired in positive ion mode using a 50 μm pixel spacing, 115 laser shots, 60% laser power, and a mobility window between 0.95 and 1.01 1/K_0_. The resulting data were analyzed using SCiLS software, which enabled visualization of ion images based on CCS values.

## Data and code availability

A web application for code-free data exploration of the datasets produced in this study was developed using R (https://cran.r-project.org/) and Shiny (https://shiny.posit.co/) and is available at https://01a19d62-3d74-cbff-ab12-2f91be8500dd.share.connect.posit.cloud/?private_link_token=siKvQ4WSouyJiAimIL3mkUqLsPxIbY19pOGtYiWA9x1Z56bnDjMmPwQc3xTj7PvH

## Author contributions

KR and LCL contributed equally to this study. LCL, KR, WP, and NSS conceptualized and wrote this manuscript. LCL prepared materials for DNA and RNA sequencing and metabolite profiling. LCL performed DNA and RNA extractions, and PR performed alkaloid extractions. CD optimized nuclei isolation and HMW DNA extraction protocol for *M. speciosa*. KB performed draft genome assembly. LCL performed genome assembly, scaffolding, genome annotation, and transcriptomic analyses. KR performed analysis of snRNA-seq data, identification of cell type, homology searches, and mapping MIA genes to the Seurat object. WP processed snRNA-seq reads, created the Seurat object, performed hdWGCNA, and created the GRN network. KR and WP analyzed hdWGCNA data, and KR and LCL analyzed GO terms of modules. CG and BP performed MALDI imaging MS. SRRK, AS, and CM performed quantitation of targeted metabolites, and qualitative identification of target metabolites. LCL, KR, WP, and NSS contributed toward interpretation of all analyses.

## Acknowledgements

All libraries for sequencing were prepared at the University of Florida ICBR gene expression and genotyping core (RRID:SCR_019145) and next generation sequencing Core (RRID:SCR_019152).

## Correspondence

Correspondence to Satya Swathi Nadakuduti

