## Supplemental figures for "Single-Cell and Multi-Omics Analyses Reveals Cellular Basis of Monoterpene Indole Alkaloid Accumulation in *Mitragyna speciosa*"

### Supplementary Figures

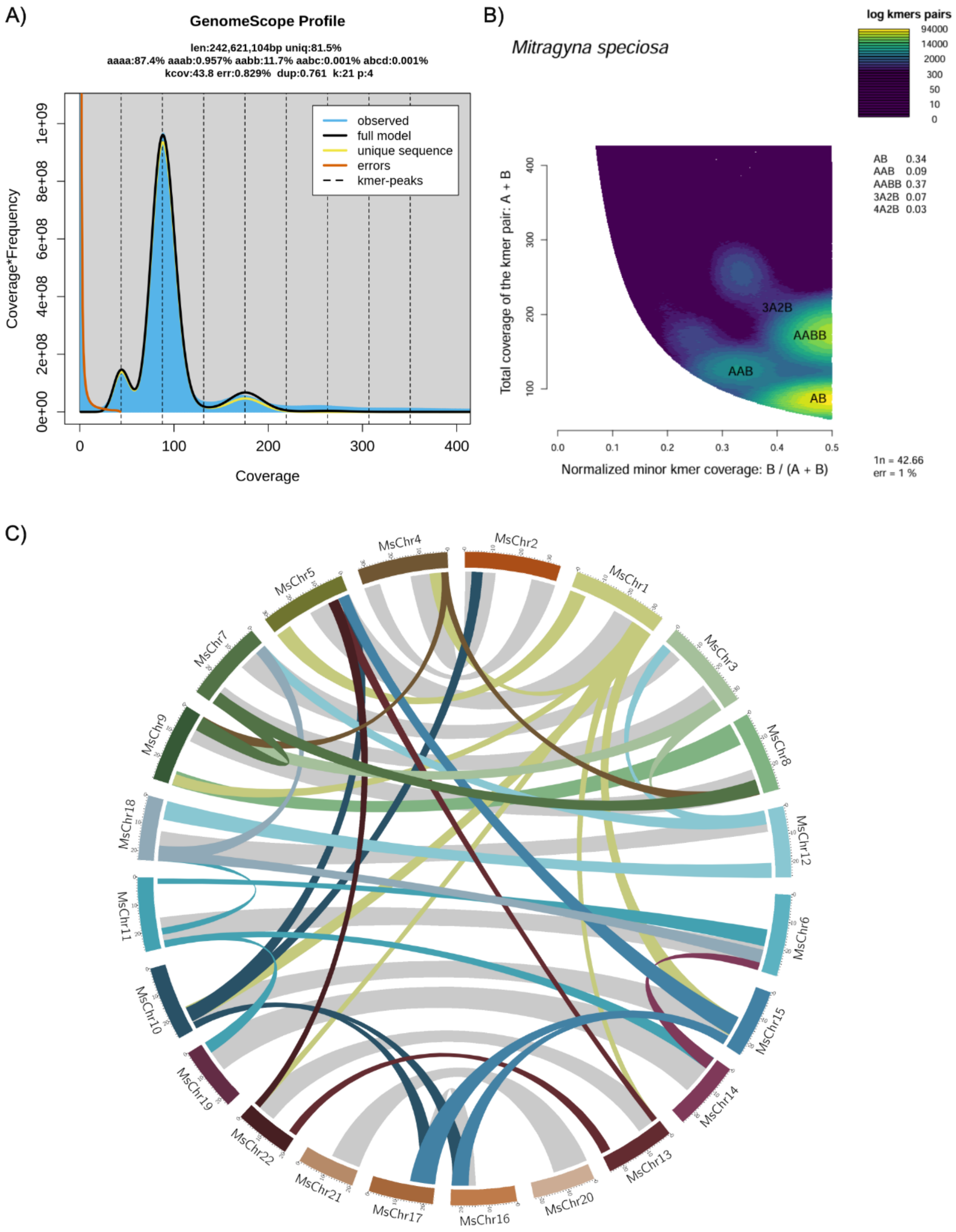


**Supplementary Fig. S1**. A) *K*-mer (21-mer) spectral analysis of *M. speciosa* v 3.0 and B) Smudgeplot ploidy estimation indicate *M. speciosa* is an allotetraploid. C) Collinear links between *M. speciosa* v 3.0 subgenomes, ranging from regions 200 kb to 1 Mb. Accompanying Fig. 1.

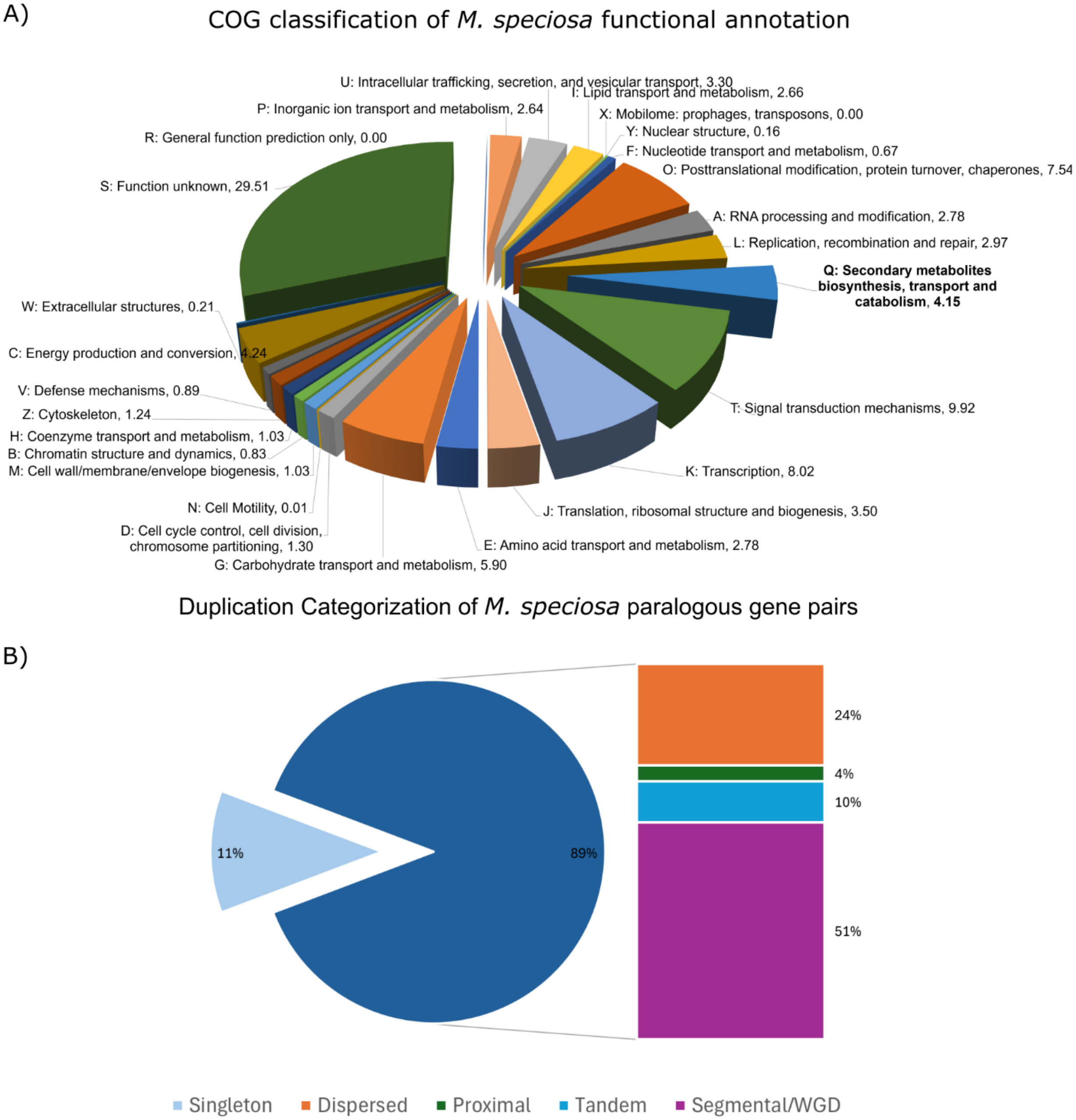


**Supplementary Fig. S2.** A) Clusters of Orthologous Groups (COG) categories and the percentage of functionally annotated *Mitragyna speciosa* cv1 genes with a COG annotation. B) Classification of gene duplications identifies in *M. speciosa* v 3.0 by McScanX

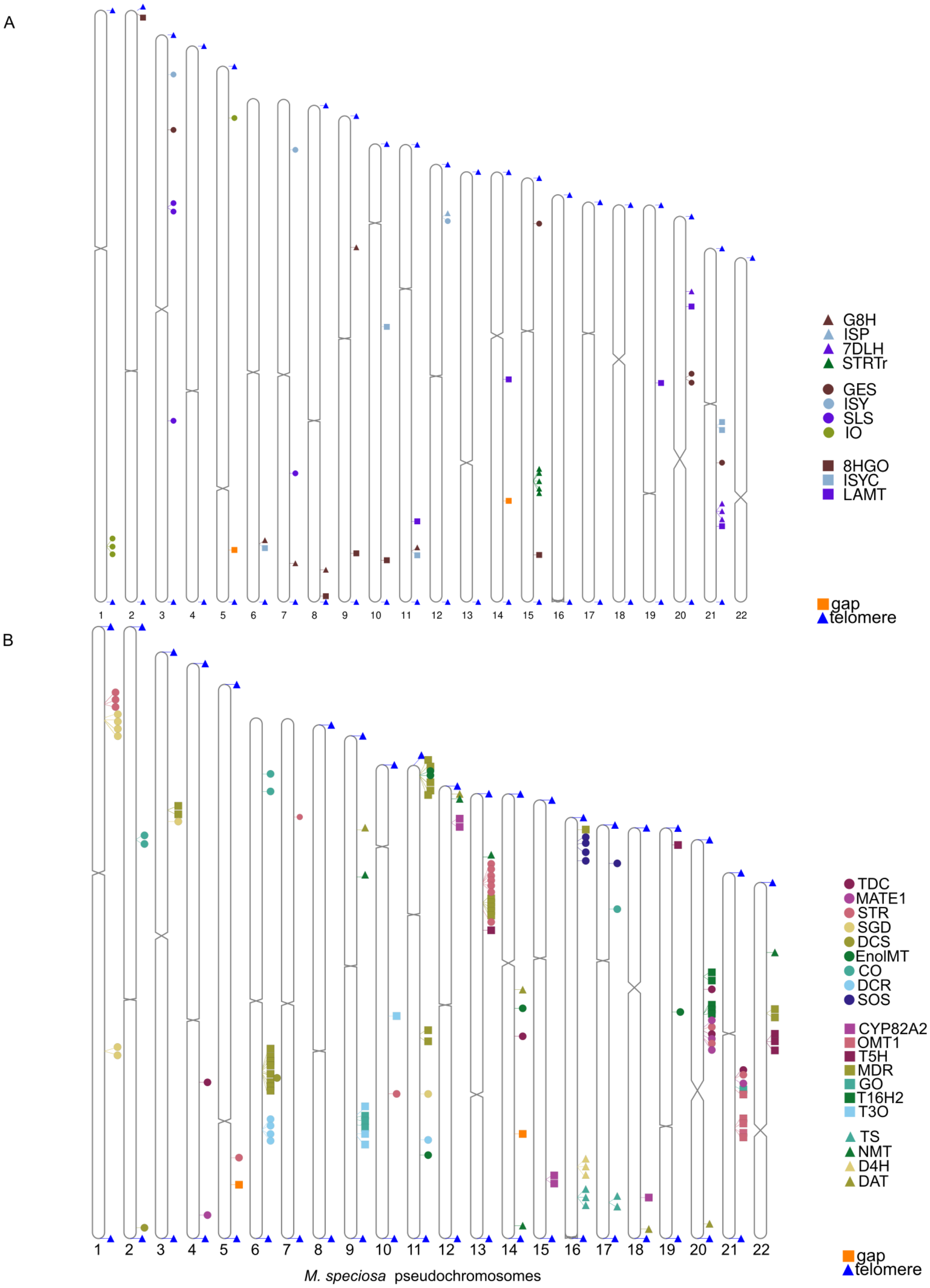


**Supplementary Fig. S3.** Localization of A) Secoiridoid and B) MIA biosynthetic genes in *M. speciosa* genome.

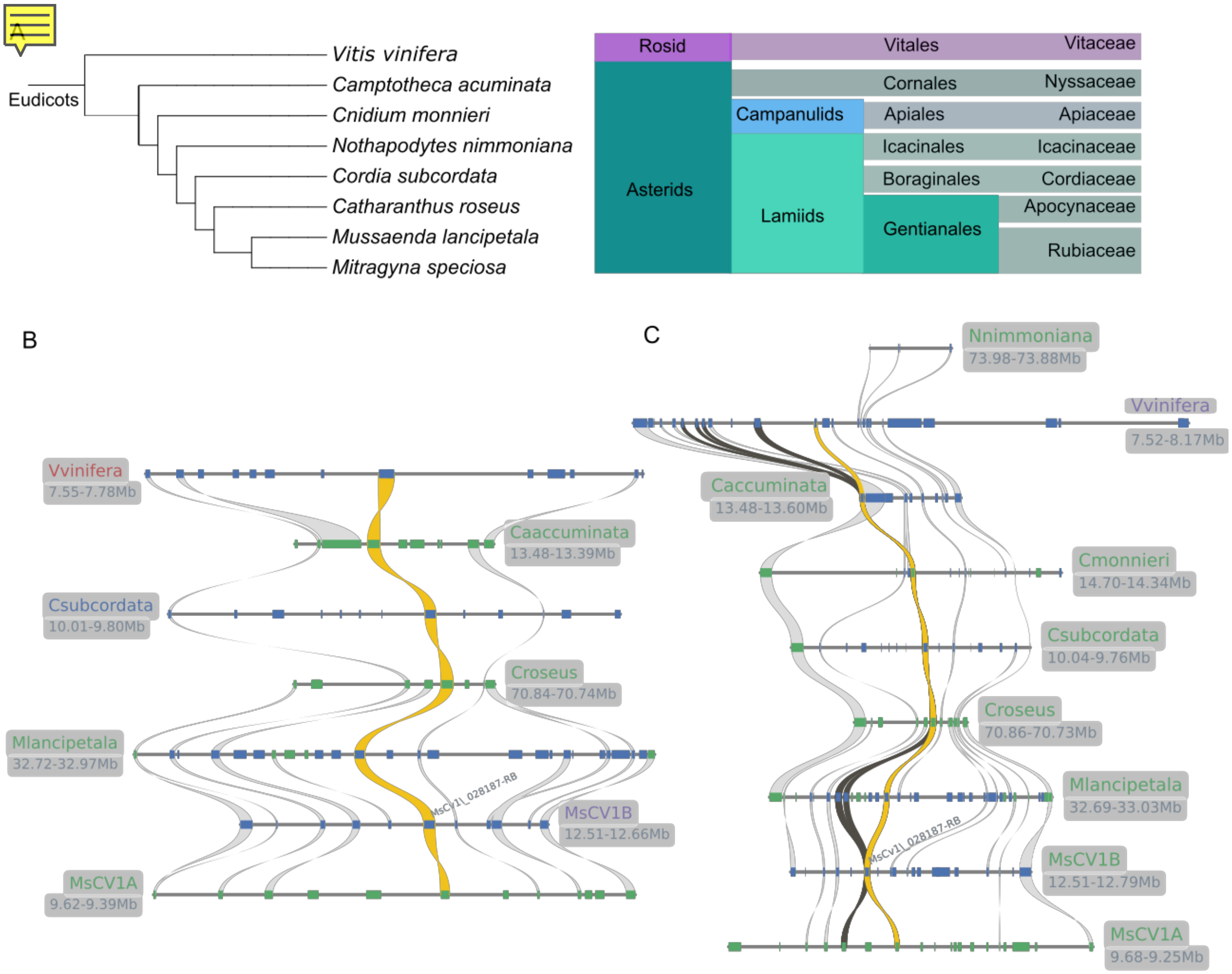


**Supplementary Fig. S4:** Conservation of MIA biosynthetic genes in plants. A) Selected species for evolutionary analyses and their taxonomic ranks B) Microsynteny analysis centered on *MsGES*, highlighting the corresponding syntenic region across species. C) Microsynteny analysis based *VvGES* (highlighted yellow), with duplicated orthologous regions corresponding to *MsGES* highlighted in dark gray. Use *V. Vinifera* as reference revealed conservation of the gene in additional species, likely reflecting reduced collinearity of this region among more divergent species in the analysis shown in panel B.

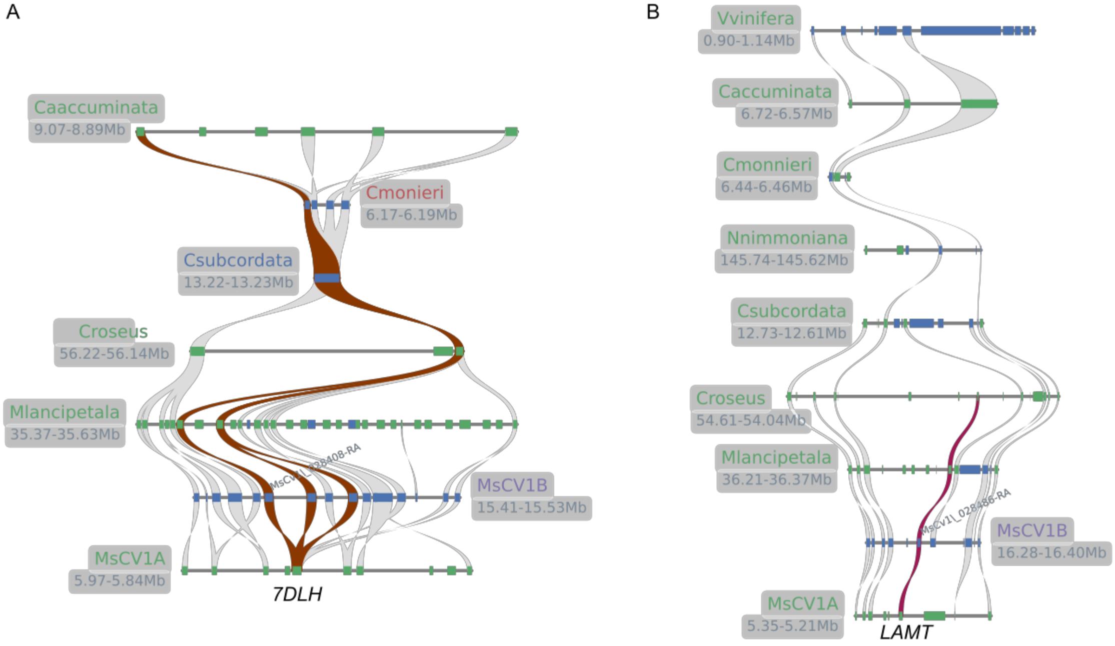


**Supplementary Fig. S5**: Microsyntenic analysis of A) 7 DLH and B) LAMT. Species are: *Vitis vinifera, Camtotheca accuminata, Cnidium monnieri, Nopathodates nimmoniana, Cordia subcordata, Catharanthus roseus, Mussandeae lancipetala,* and *Mitragyna speciosa.*

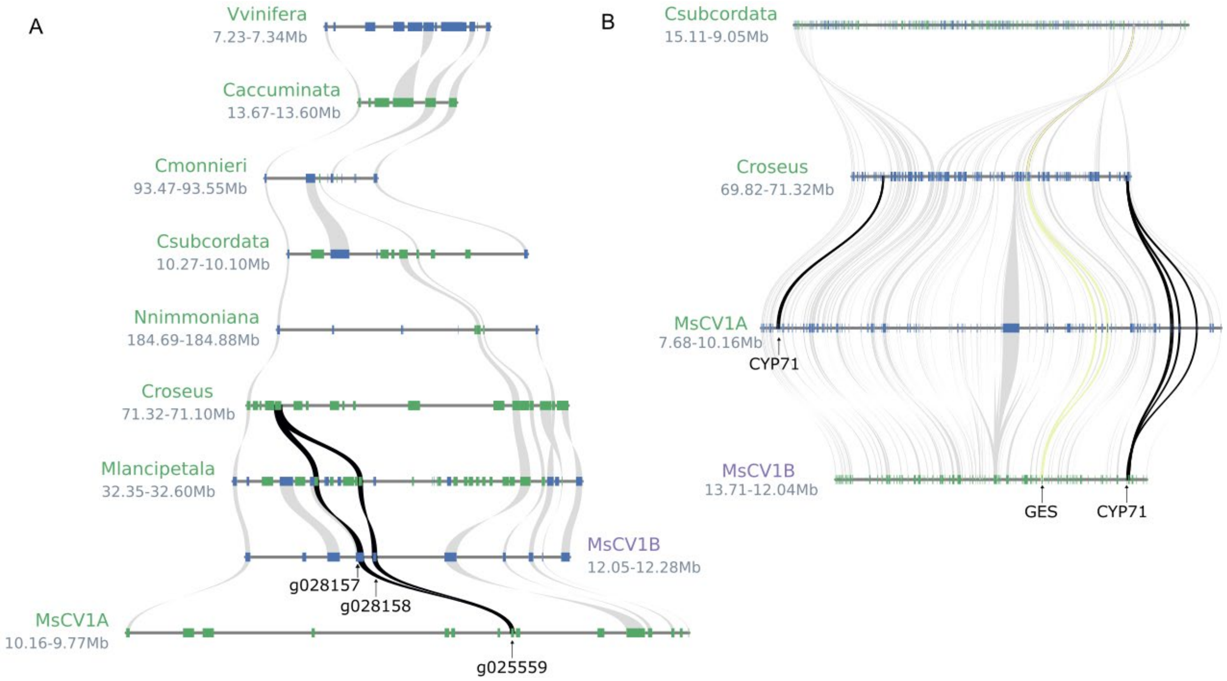


**Supplementary Fig. S6:** Conserved MIA hydroxylating CYP450s in Gentianales. A) Microsynteny analysis of Chrm 21 and 20 CYP450s B) Microsynteny analysis of tandem CYP450 cluster in *M. speciosa* Chrm 20.

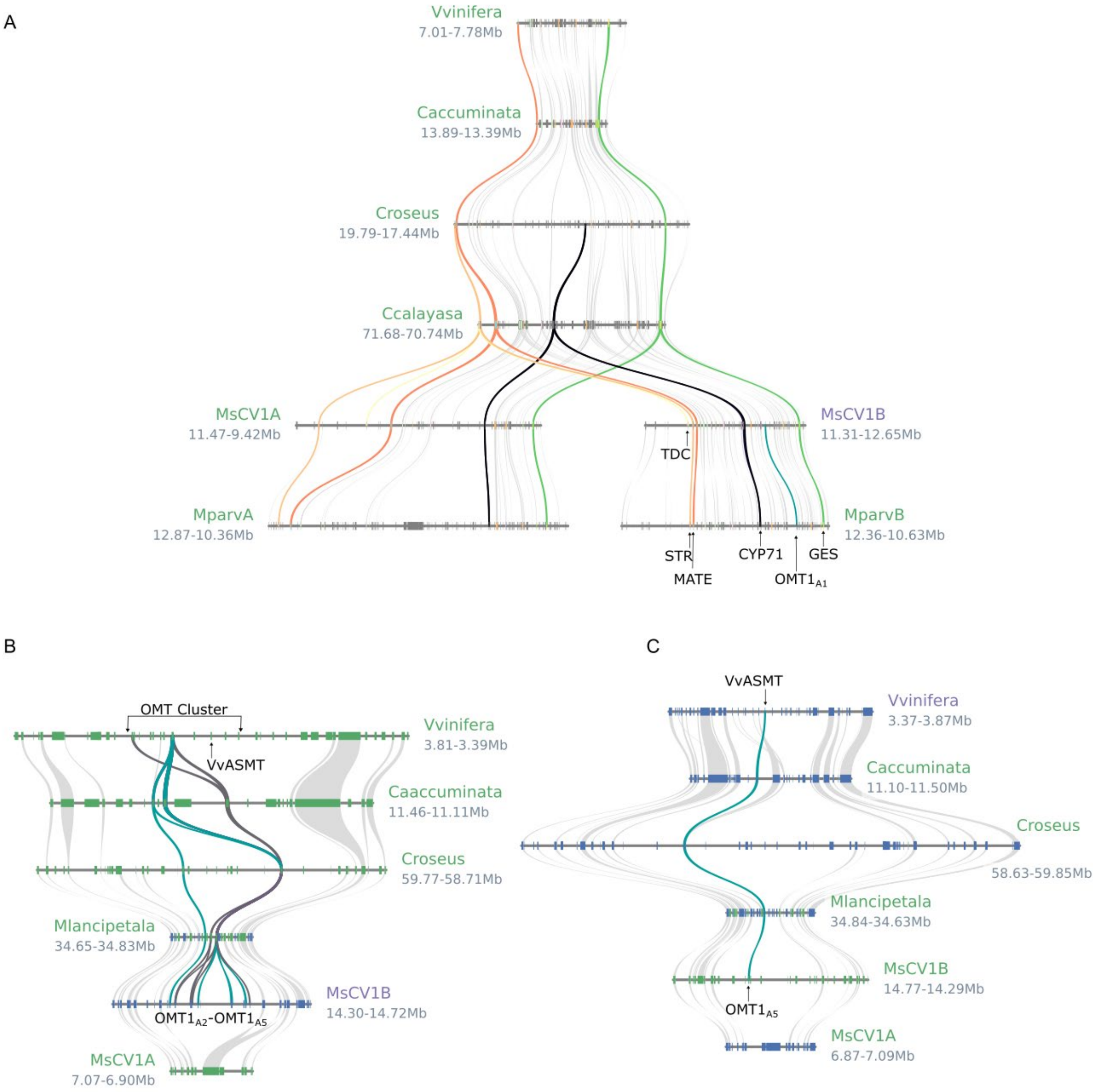


**Supplementary Fig. S7:** A) Subgenome specific conservation of MIA BGC; B) collinearity analysis of OMT cluster and C) *VvASMT* and subgenome specific retention of OMTs in Mitragyna MIA BGC.

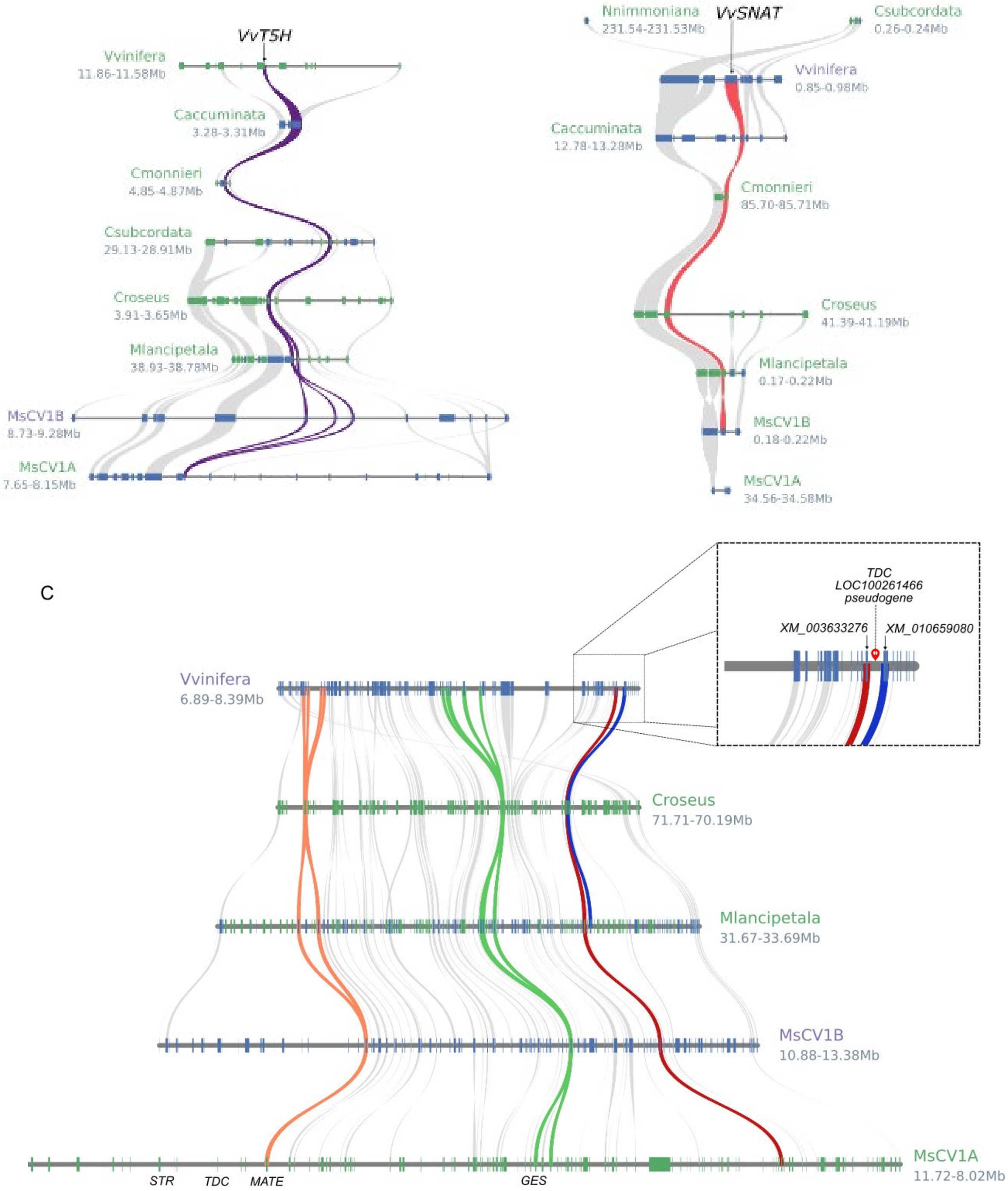


**Supplementary Fig. S8:** Conservation of melatonin biosynthetic genes in plants. A) Microsyntenic analysis of *T5H* across eudicots. B) Microsyntenic analysis of *SNAT* across eudicots C) Identification of the *V. vinifera TDC* pseudogene localized near the conserved block which evolved the MIA BGC in Gentianales. Links represent genes colinear with *MsMATE* (orange) and *MsGES* (Green). Tryptophan decarboxylase pseudogene of *V. vinifira* was located by highlighting flanking genes red and blue.

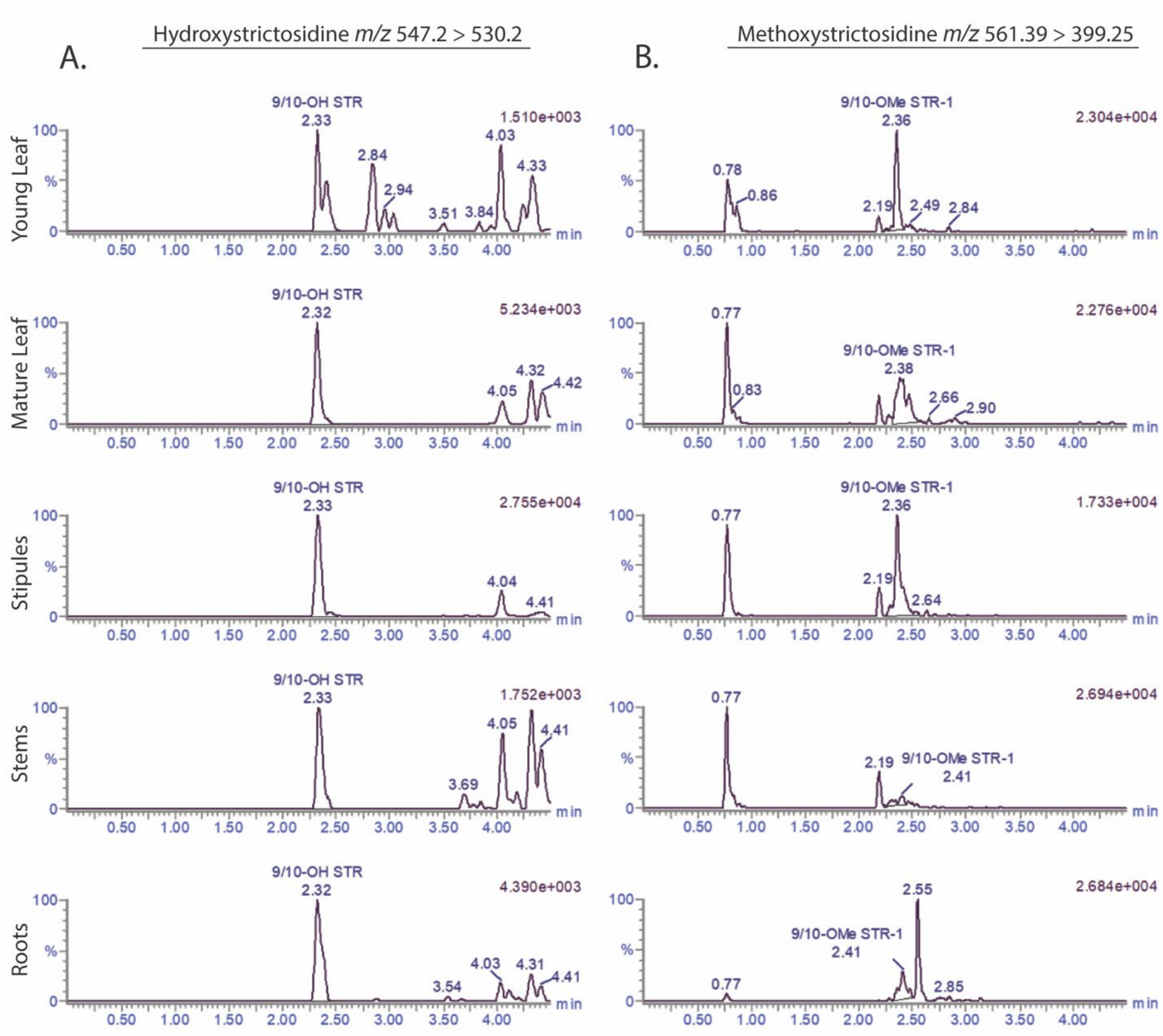


**Supplementary Fig. S9.** Chromatograms of MIA compound fingerprinting in *M. speciosa* extracts of young lea, mature leaf, stipules, stems, and roots A) Hydroxystrictosidine (m/z 547.2-530. 2) retention time of 2.33 min. B) Methoxystrictosidine (m/z 561.29-399.25) retention time of 2.36 min.

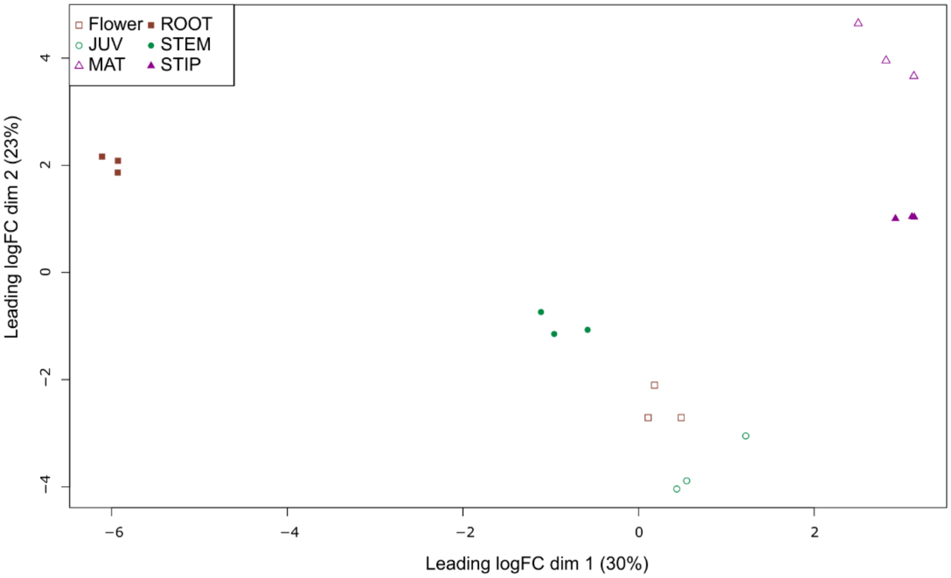


**Supplementary Fig. S10.** Overview of transcriptomic profile of *M. speciosa* tissues showing the variance captured by the transcriptomes analyzed.

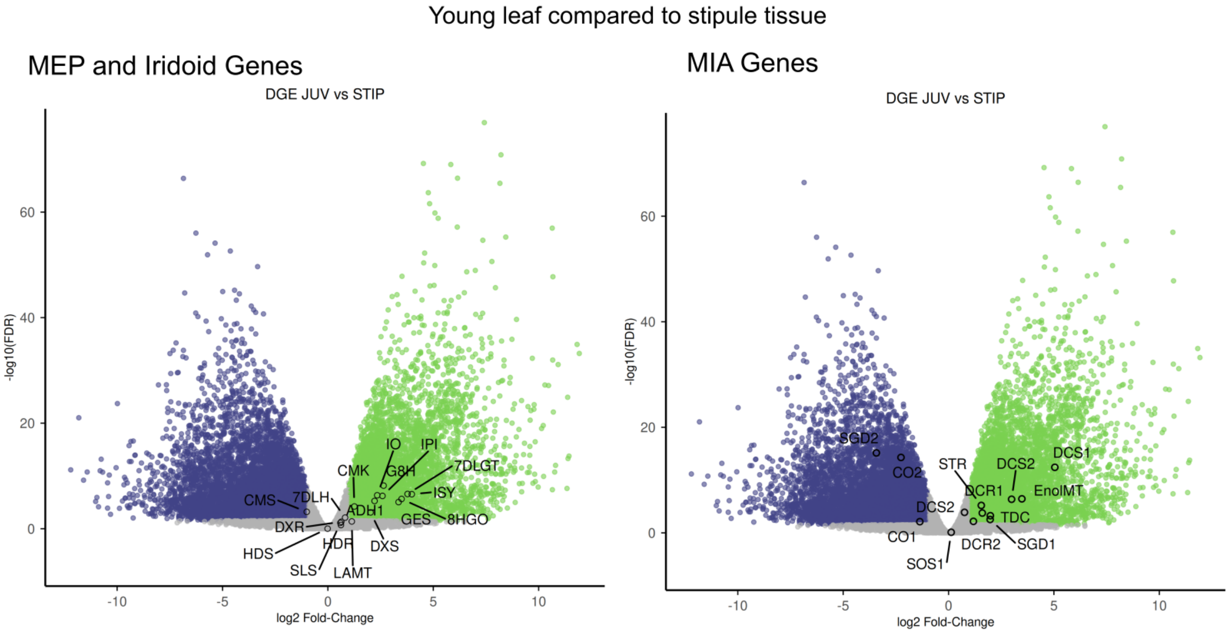


**Supplementary Fig. S11.** Differential expression of MEP, Iridoid, and MIA biosynthetic genes in *M. speciosa.*

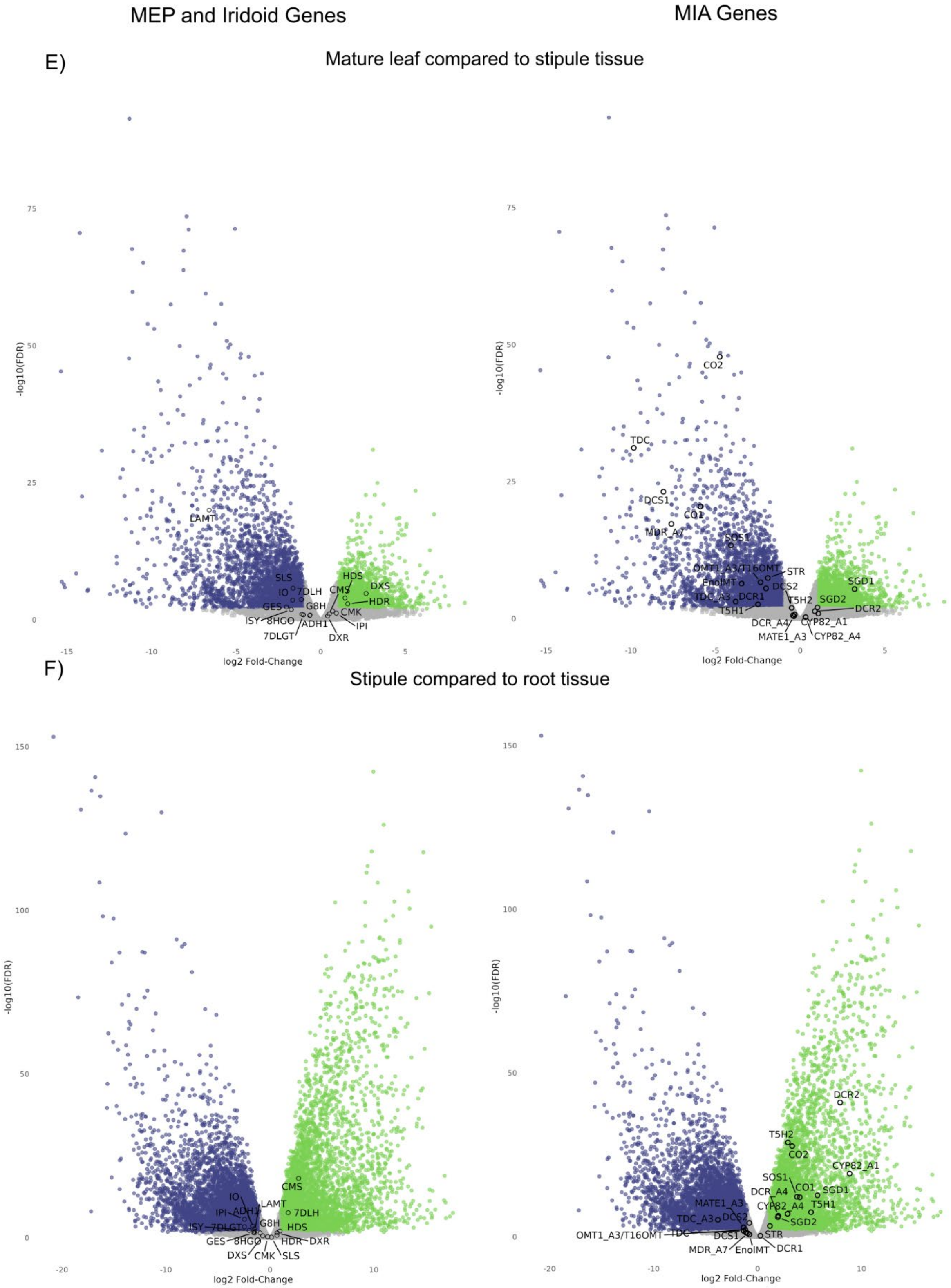


**Supplementary Fig. S12.** Differential expression of MEP, Iridoid, and MIA biosynthetic genes in *M. speciosa.*

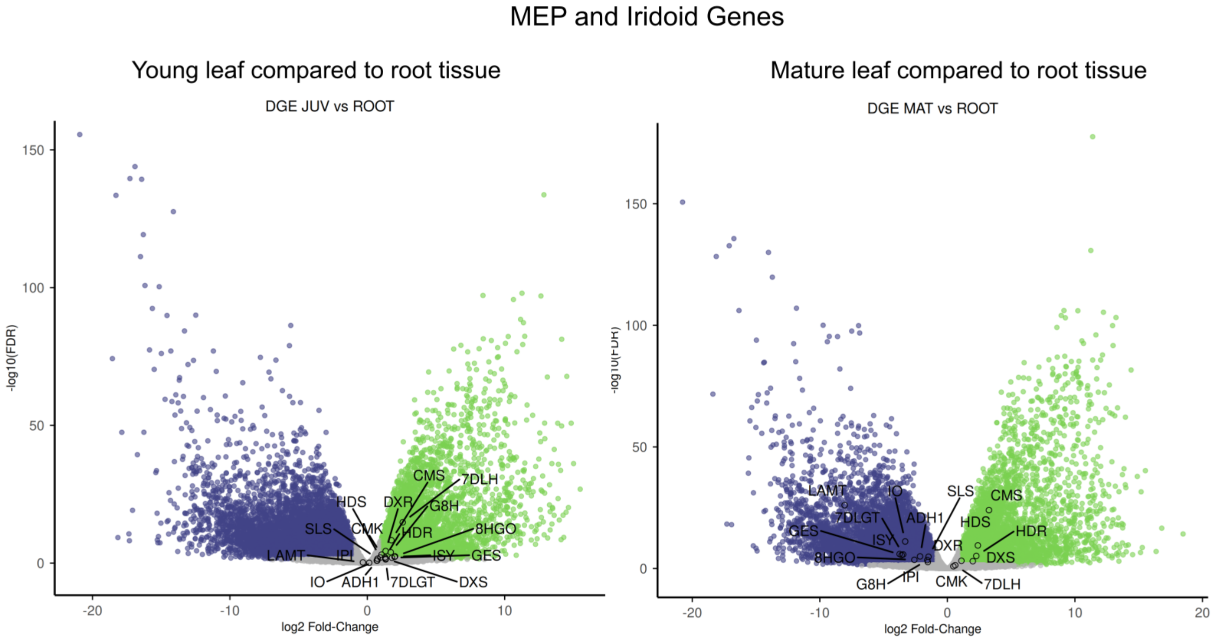



**Supplementary Fig. S13.** Differential expression of MEP, Iridoid, and MIA biosynthetic genes in *M. speciosa*.

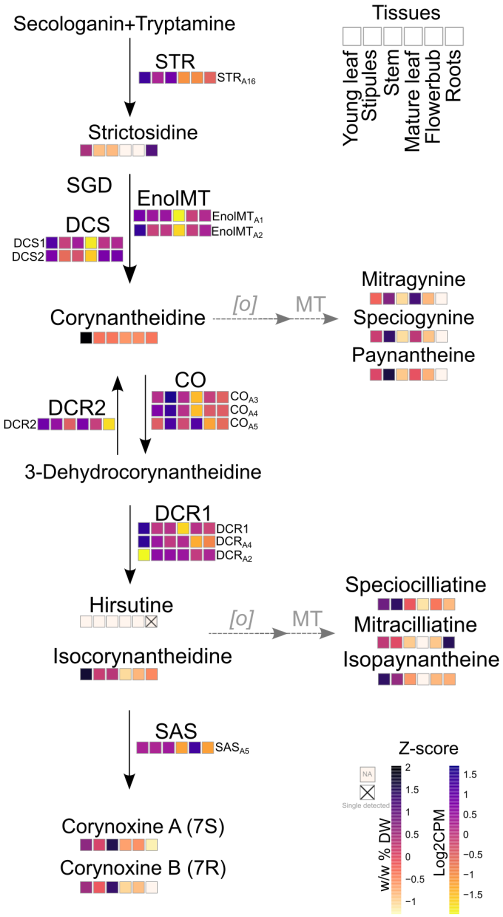


**Supplementary Fig.S14.** A) Relative Expression (Z-scores) of MIA biosynthetic genes and alkaloid concentrations (Z-scores of w/w %) *M. speciosa* tissues. Boxes marked with an X were the only tissue in which a metabolite was detected.

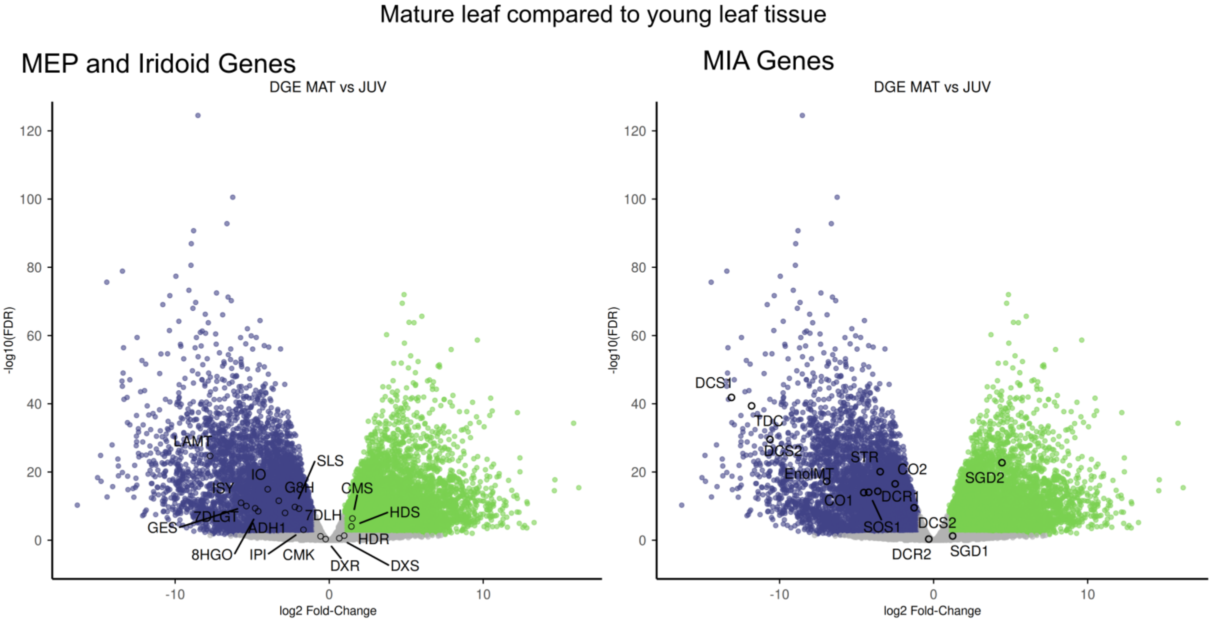


**Supplementary Fig. S15.** Differential expression of MEP, Iridoid, and MIA biosynthetic genes in *M. speciosa* in mature leaf relative to young leaf tissue.

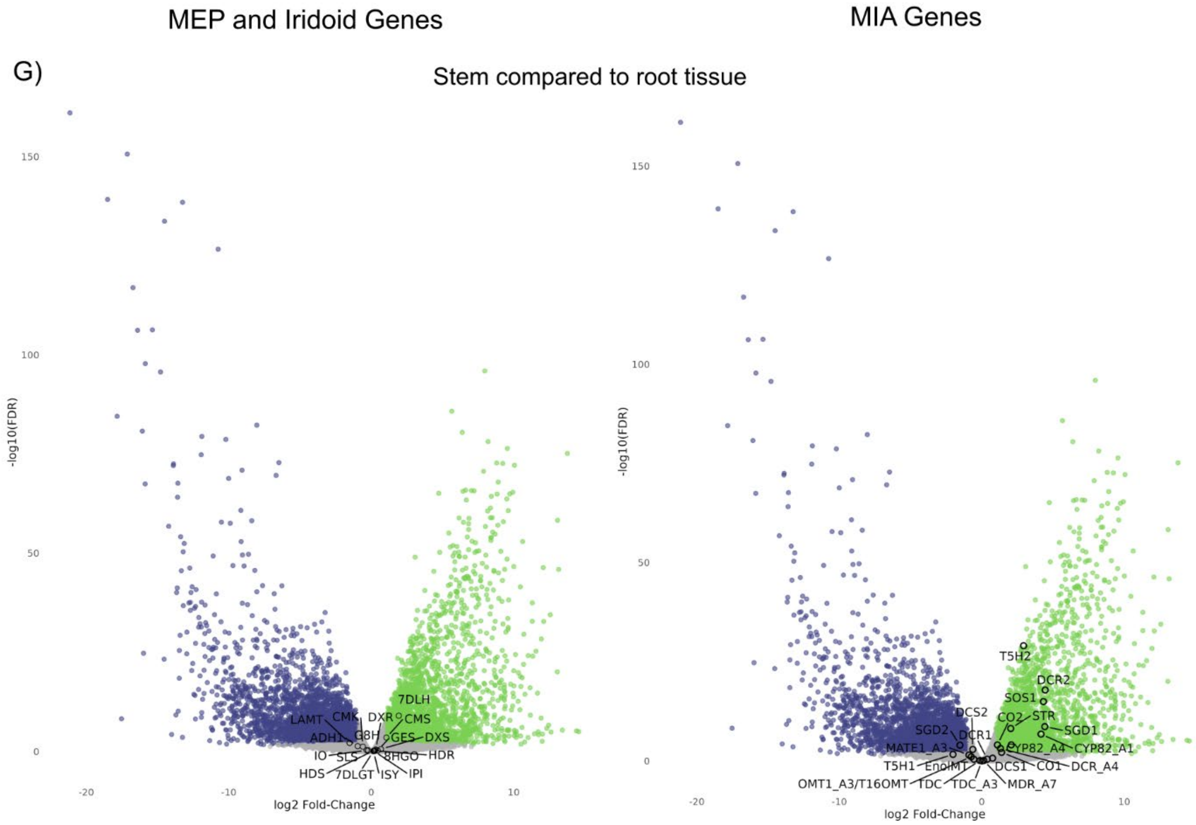


**Supplementary Fig. S16.** Differential expression of MEP, Iridoid, and MIA biosynthetic genes in *M. speciosa* in stem relative to root tissue.

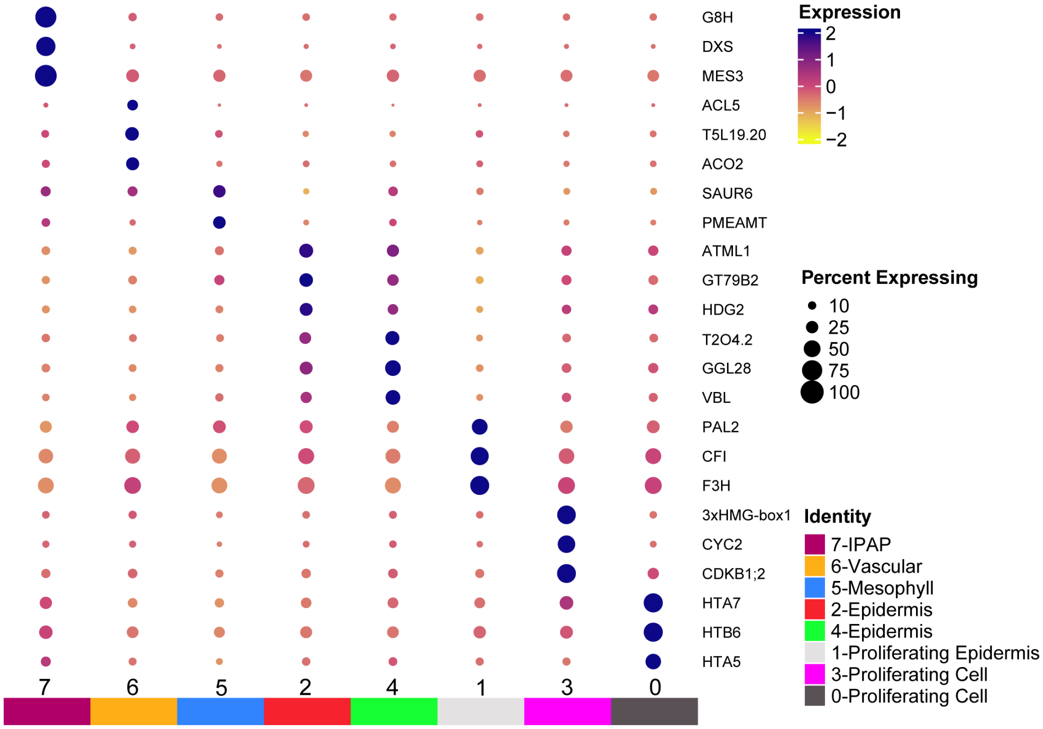


**Supplementary Fig. S17**. Marker genes from *A. thaliana* and *C. roseus* to delineate cell type. 7: IPAP, 6: vasculature. 5: mesophyll, 2, 4: epidermis, 1: proliferating epidermis, 3,0: proliferating cell. Identities of marker genes provided in Supplementary Table S11.

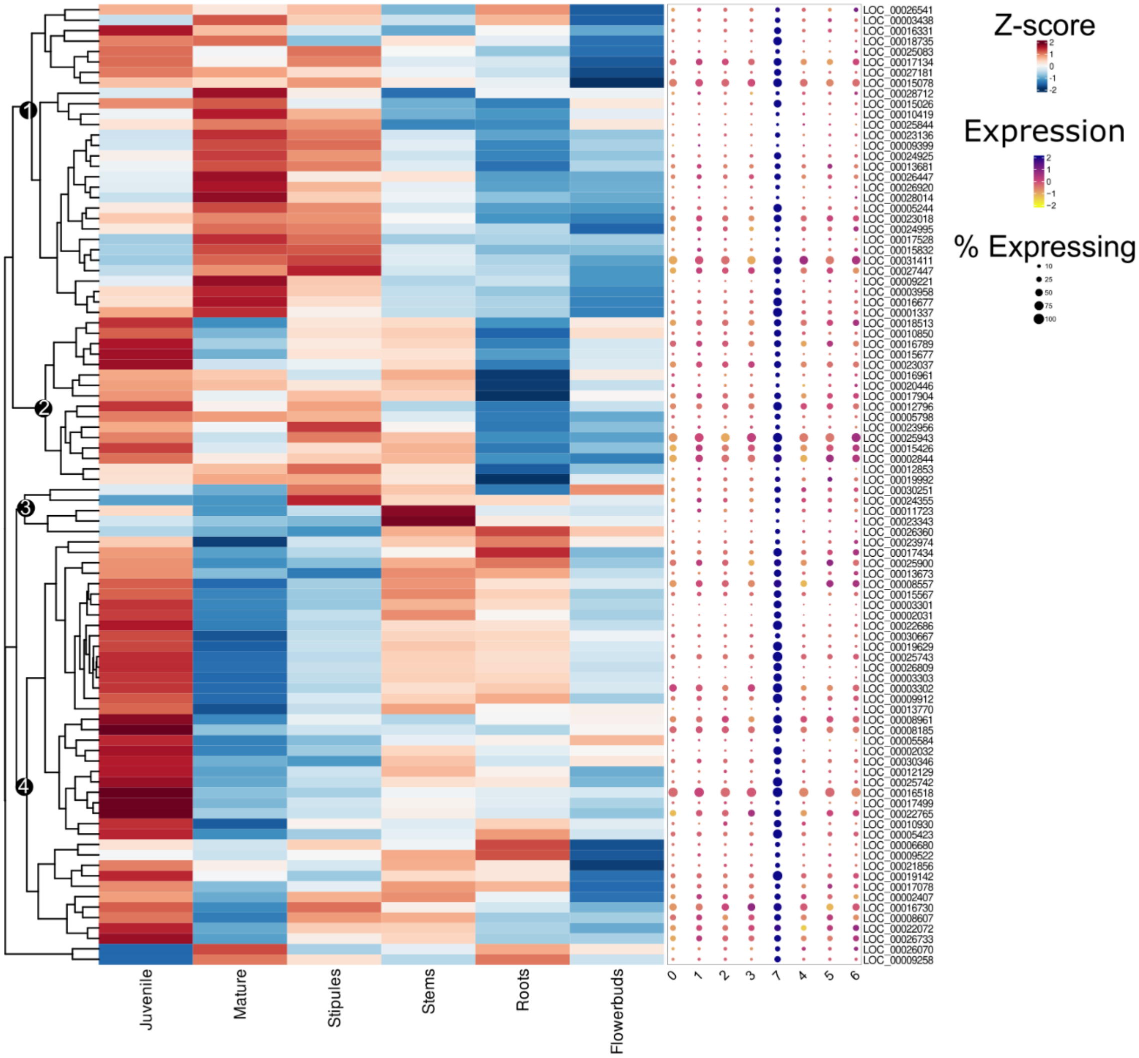


**Supplementary Fig. S18. Overview of IPAP specific transcriptomic programs observed in juvenile leaves (M5). A)** Sugar sensing and iridoid biosynthesis module (5) genes**.** Z-score heatmap of gene expression of juvenile leaf co-expressed genes across 6 M. speciosa tissues and dotplot displaying cell type specific expression in juvenile leaves. Sc-RNA seq cluster annotations are as follows: 1: proliferating epidermis, 2/4; epidermis; 0/3: proliferating cells; 5: mesophyll; 6: Vascular; 7: IPAP.

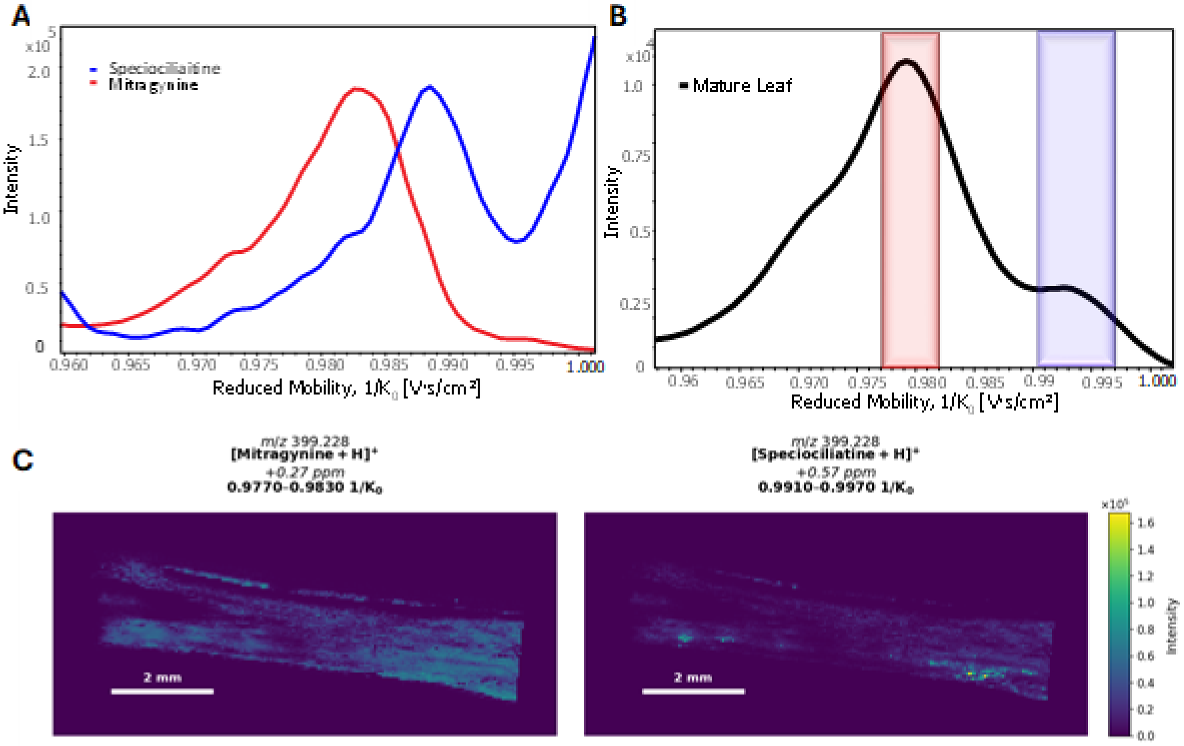


**Supplementary Fig. S19. Ion mobility analysis of *M. speciosa* alkaloid standards** (A) (red: mitragynine, blue: speciociliatine) demonstrates the separation of alkaloid isomers. (B) The averaged mobilogram from analysis of a mature kratom leaf tissue sample reveals two partially separated alkaloids present at m/z 399.228, but with different reduced mobilities. (C) Ion images generated using the shaded mobility windows in panel B result in ion images of mitragynine and speciociliatine isomers.

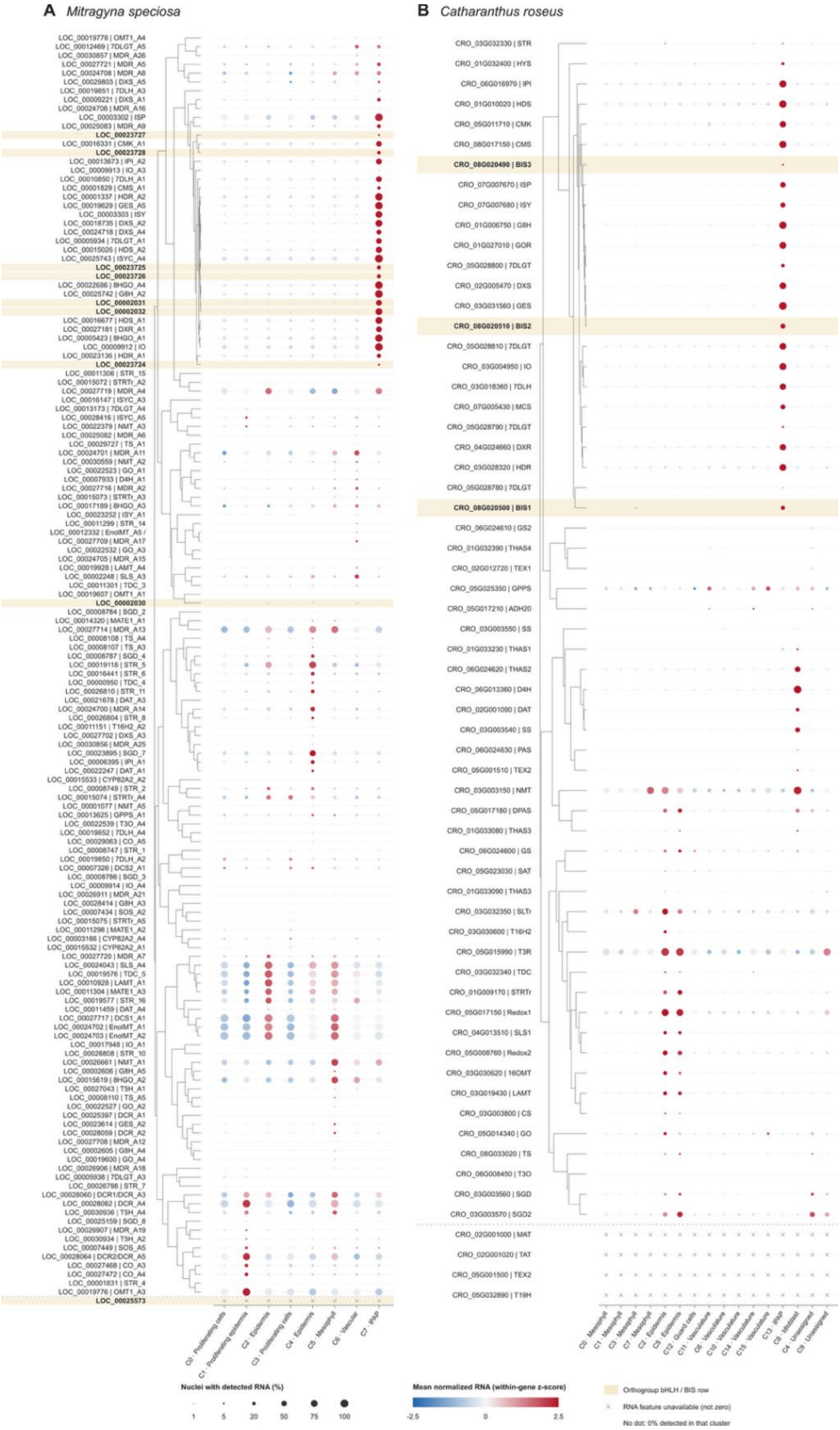


**Supplementary Fig. S20:** Gene expression of BIS-like genes are specifically detected in IPAP cells in both in M. speciosa and C. roseus, together with members of the iridoid pathway.
